# Symmetry and evolvability: Insertion tolerance in the Rossmann fold evolution

**DOI:** 10.64898/2026.12.15.773771

**Authors:** Lilian Magnus, Yusran Abdillah Muthahari, Saacnicteh Toledo-Patiño, Paola Laurino

**Affiliations:** Protein Engineering and Evolution Unit, Okinawa Institute of Science and Technology (OIST), Okinawa, Japan; Molecular Bioengineering Group, Okinawa Institute of Science and Technology (OIST), Okinawa 904-0495, Japan; Institute for Protein Research, Osaka University, Suita, Japan; Department of Cellular Engineering and Biocatalysis, Instituto de Biotecnología, Universidad Nacional Autónoma de México, 62210 Cuernavaca, México

## Abstract

Symmetry is a recurring feature of the protein universe, found both within protein domains and in multimeric protein complexes. While the benefits of maintaining internal symmetry within a protein domain have been discussed, whether symmetry influences the evolvability of a fold remains an open question. To explore this topic, we focus on two superfamilies of the Rossmann fold: the pseudosymmetric NAD(P)-binding and the asymmetric FAD-binding Rossmann fold. First, we confirm the presence of the symmetric subunits within the NAD(P)-binding fold, and the absence of equivalent symmetry within the FAD-binding fold. Using geometric and structural analysis of the cofactor binding pockets, we demonstrate that while both folds share a common ADP-binding unit, the underlying architecture of each fold constrains the cofactor binding mode: in NAD(P)-binding folds, each symmetric subdomain predominantly binds one half of the cofactor, whereas in FAD-binding folds, both subdomains contribute to binding each moiety. This divergence further extends to insertion patterns, and we find that the underlying architecture and cofactor-binding mode appear to shape the distribution and length of insertions, enabling the two superfamilies to follow distinct evolutionary pathways. Together, our findings suggest that internal symmetry, or its absence, is associated with differences in where insertions are tolerated, and may therefore influence protein evolvability of the NAD(P)- and FAD-binding Rossmann fold.

## INTRODUCTION

Protein domains are structural units within proteins that can fold and evolve independently, conferring distinct functions (Dawson et al., 2017). These domains, often referred to as the evolutionary building blocks of proteins, can be shuffled and exchanged, facilitating functional diversity across biological systems (Dohmen et al., 2020; Koide, 2009). Protein domains are naturally also subject to evolution and can adapt to different functions, environments, substrates, and cofactors. However, evolvability is not uniform across all protein domains: while most protein folds carry only one or two functions, a few, like the TIM-barrel and the Rossmann fold, carry well over a hundred (Osadchy & Kolodny, 2011; Tóth-Petróczy & Tawfik, 2014). What factors influence protein evolvability has been previously discussed, with parameters such as initial level of new function, thermodynamic stability, robustness, and innovability raised as potential contributors (Buda et al., 2023; Masel & Trotter, 2010; Tokuriki & Tawfik, 2009). As the concepts of robustness and innovability in part counteract each other, Tóth-Petróczy and Tawfik discussed the importance of scaffold polarity in unifying these two concepts (Dellus-Gur et al., 2013; Tóth-Petróczy & Tawfik, 2014). Under this hypothesis, more evolvable domains contain both highly conserved and variable residues around the active site. This scaffold-polarity hypothesis could account for the discrepancy of the evolvability within protein folds. However, what other underlying architectural features might impact evolvability, and especially how this operates within, rather than between, domain classes, has not yet been addressed.

One architectural feature that could plausibly generate this kind of polarity is internal symmetry. Symmetry is a theme prevalent across nature, and as many of the major protein folds also show some form of rotational symmetry, the protein universe is no exception (Duarte et al., 2022). Internal symmetry is considered to have emerged through successive rounds of oligomerization, duplication and fusion events (Blaber et al., 2012; Söding & Lupas, 2003). Observed symmetry is often lost within the primary sequence, suggesting that evolutionary constraints are much stronger for tertiary structure symmetry (Söding & Lupas, 2003). Why symmetry remains such a highly utilized architecture within protein evolution is under discussion, with possible explanations including increased stability and robustness, as well as the reduced genetic burden of reusing an existing domain rather than evolving a new one (Blundell & Srinivasan, 1996; Johnston et al., 2022). However, considering how strong the preference for symmetric architecture is, there are many aspects of the evolutionary mechanism behind it that we do not yet understand. For example, what constraints does established symmetry place on the evolvability of proteins?

To compare the evolvability of symmetric and asymmetric folds without the confounding influence of different protein folds and functions, we focus on the Rossmann fold, a protein domain whose superfamilies include both symmetric and asymmetric structures. The Rossmann fold is prevalent across diverse organisms and was likely well represented in the last universal common ancestor (LUCA) (Aravind et al., 2002; Medvedev et al., 2021). Able to bind a large variety of nucleotide cofactors and needed in over 300 enzymatic reactions, the Rossmann fold is vital for metabolic catalysis in the cell (Medvedev et al., 2019; Tóth-Petróczy & Tawfik, 2014). Structurally, the canonical Rossmann fold belongs to the β/α protein class, consisting of six parallel β-strands in the order 3-2-1-4-5-6, interspersed with four α-helices, and is characterized by its ability to bind NAD(P) (Rossmann et al., 1974) (**Fig. 1**). Due to its topology and strand order, it has been suggested that the canonical Rossmann fold originated from duplication of an ancestral three-stranded unit (Carugo & Argos, 1997), giving rise to the recognizable internal symmetry of the NAD(P)-binding Rossmann fold. However, large variations in structure are present between Rossmann fold superfamilies, primarily to accommodate the binding of different nucleotide cofactors (Toledo-Patiño et al., 2022), and internal symmetry is therefore not observed in all superfamilies.

**Fig. 1:**
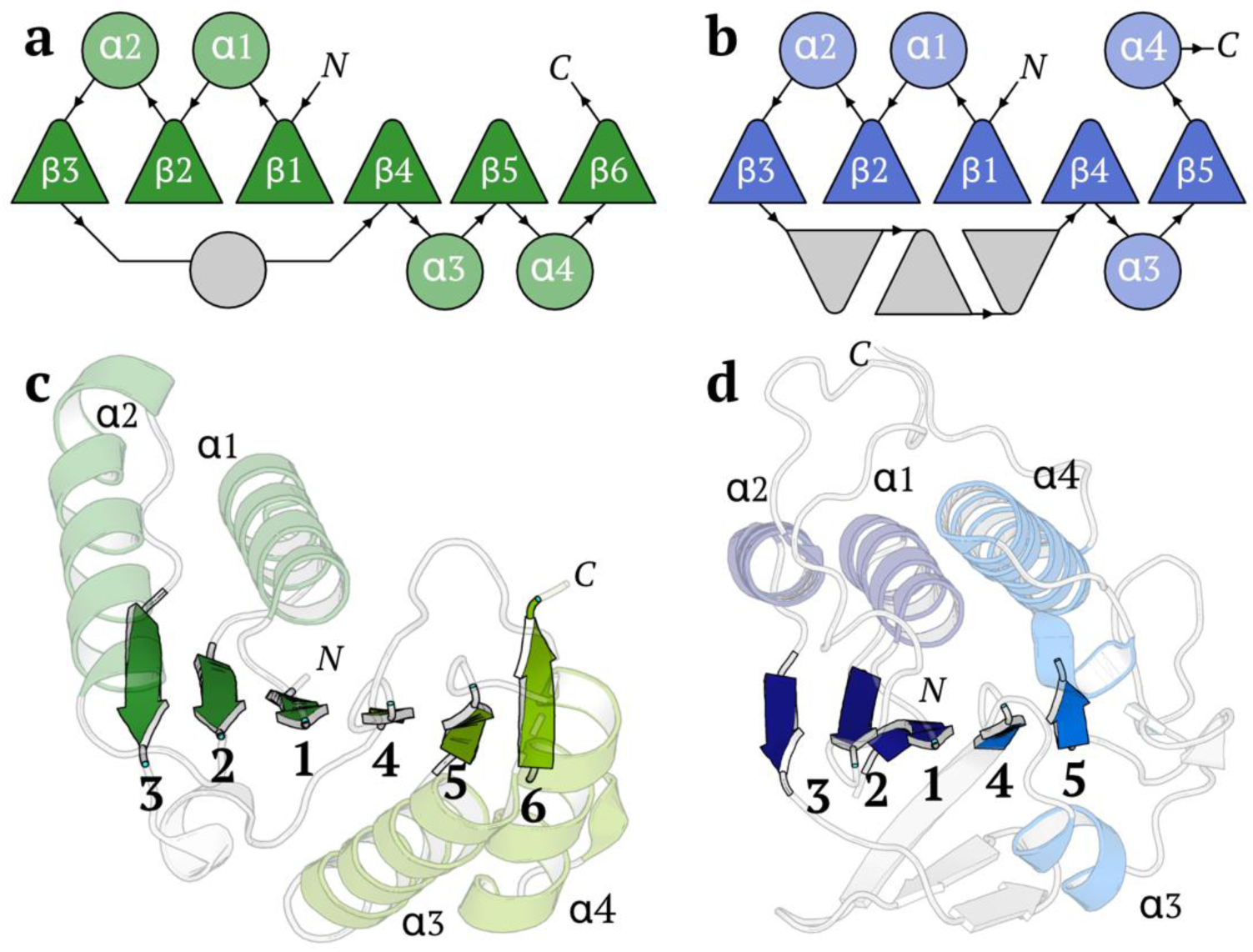
Topology and structural representation of the NAD(P)-binding and the FAD-binding Rossmann fold. (**a-b**) Schematic of the canonical secondary structure topology of the two Rossmann fold superfamilies studied here. Members of both superfamilies have a central β-sheet with a strand order of 3-2-1-4-5-6 for the NAD(P)-binding Rossmann fold (**a**) and 3-2-1-4-5 for the FAD-binding Rossmann fold (**b**). Both folds contain four α-helices positioned between the β-strands. The two folds differ in the connector between β-3 and β-4: the NAD(P)-binding fold contains an additional helix, while the FAD-binding fold contains a three-stranded β-sheet. The strand and helix numbering here is used throughout the manuscript. β-strands are shown as triangles, α-helices as circles. N and C indicate the N- and C-termini. (**c-d**) Structural representation of the two superfamilies. The representative was illustrated from PDB ID 1GV0 for the NAD-binding Rossmann fold (Dalhus et al., 2002) (**c**) and 2CVJ (Kashihara et al., 2005) for the FAD-binding Rossmann fold. Secondary structural elements were colored by their half subdomains. Long inserted structures within the FAD-binding Rossmann fold have been omitted for clarity.

We focus on two prominent Rossmann fold superfamilies during this study: the NAD(P)-binding Rossmann fold (**Fig. 1a,c**) and the FAD-binding Rossmann fold (**Fig. 1b,d**). As the main binding domain of their associated cofactors, both folds are well represented, with numerous associated structures within their respective superfamilies in the Evolutionary Classification of Protein Domain Structures (ECOD) database (Cheng et al., 2014). This is partially explained by the central roles both NAD and FAD play in cellular metabolism and redox balance, where they fulfill complementary functions as a moderately strong reducing agent (NAD) and a strong oxidizing agent (FAD), respectively (Hanukoglu, 2017). Despite their functional divergence, structurally, NAD and FAD are similar as they share an identical ADP moiety. As this is the area of the cofactor recognized by the shared binding motifs, these motifs and the structure of the associated first two β-strands are highly conserved (Wierenga et al., 1985). This conservation, however, is not reflected in the latter part of the fold: the FAD-binding Rossmann fold has only five β-strands and differs in the position of the latter two α-helices, thereby losing the internal symmetry observed in the NAD(P)-binding Rossmann fold.

Within this study, we investigate whether the internal symmetry present exclusively in the NAD(P)-binding fold and not the FAD-binding fold influences the evolvability of these two Rossmann fold superfamilies. We first identify the symmetric subunits of the Rossmann fold using a structural comparison network of the two-fold halves. We confirm that the fold structure is highly similar in the first β-α-β unit, which binds the ADP moiety, while the remainder of the cofactor-binding region differs between the two halves. Lastly, we observe what areas of the fold are most often targeted by insertions, as a proxy for evolvability. We find that the internal symmetry is associated with differences in insertion tolerance: NAD binding utilizes a symmetric scaffold with evenly distributed structural polarity in both Rossmann fold halves, consistent with constraints on insertions. In contrast, for FAD-binding, asymmetry is required to accommodate different flavin moieties, and allows greater insertion tolerance within the Rossmann fold. In conclusion, we report an association between internal symmetry and insertion patterns and its possible consequences for protein evolvability.

## RESULTS

### 1. Determination of the Symmetric Subunit of the Rossmann Fold

To define the Rossmann fold symmetry, we oriented ourselves on previous studies from Carugo and Argos (1997) and Seya *et al*. (2026). The NAD(P)-binding fold has been proposed to be a tandem repeat of the initial three-strand unit (Carugo & Argos, 1997), which possesses an axis of C2 rotational pseudosymmetry (Seya et al., 2026). Therefore, we decided to treat the Rossmann fold as two halves, the first being the canonical βαβαβ unit spanning the first three β-strands of the canonical Rossmann fold, and the second being the unit spanning the latter three (two in the case of the FAD-binding fold) after the switch-back.

We excised only the Rossmann fold domains from the PDB structures following the ECOD annotations (FAD: 2003.1.2.; NAD(P): 2003.1.1.) and removed all auxiliary domains, including the FAD-specific β4-β5 domain insertion. The structures were then bisected at the proposed duplication boundary: yielding "First Half" (β1–β3) and "Second Half" subdomains for both families (NAD(P): β4–β6; FAD: β4–β5) (**SI Appendix Fig. S1**). Based on an all-vs-all structural comparison using TM-align across these four subdomains, we generated a similarity network (**Fig. 2a**). The resulting network revealed a dominant cluster uniting NAD(P) First Half, FAD First Half, and NAD(P) Second Half subdomain structures (**Fig. 2b**). Examining structures at the center of these clusters reveals a shared minimal subdomain with a βαβαβ topology. The structures farther from the central cluster, or those present in other clusters entirely, tend to contain more accessory secondary structure, for example, insertions between the 2nd and 3rd β-strands (**SI Appendix Fig. S2 and S3**).

**Fig. 2:**
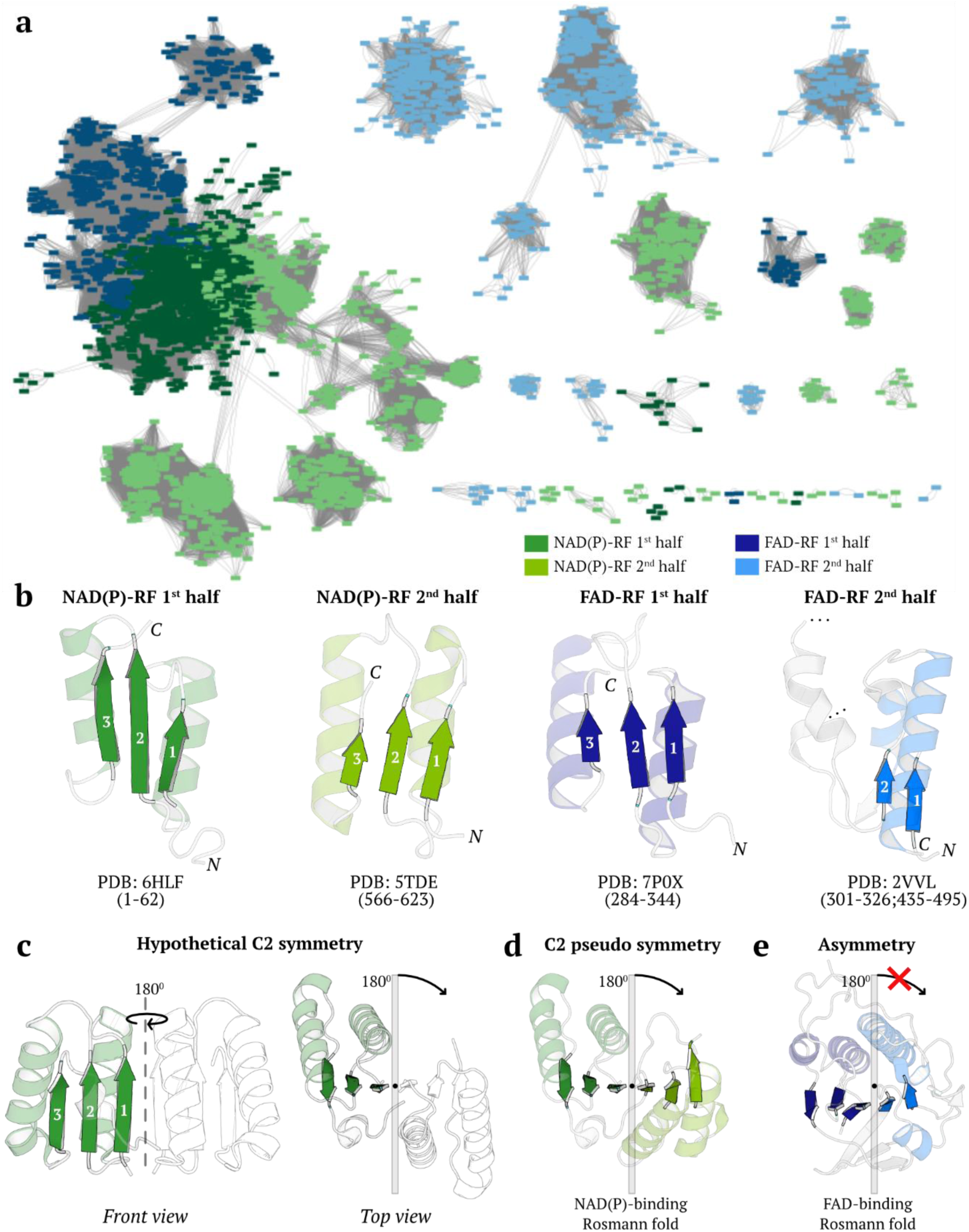
Conserved topology of the fold subunits demonstrates symmetry of the NAD(P)-binding as opposed to the FAD-binding Rossmann fold. (**a-b**) Similarity network of Rossmann fold (RF) subdomains. Structures were bisected at the boundary between the first and second βαβαβ units of the canonical Rossmann fold. Subcategories include: NAD(P)-RF First Half (β1–β3, dark green), NAD(P)-RF Second Half (β4–β6, light green), FAD-RF First Half (β1–β3, dark blue), FAD-RF Second Half (β4–β5, light blue). Edges represent structural similarity of two protein subdomains with TM-align scores > 0.6. The main cluster consists of First Half structures of both families, and Second Half structures of the NAD(P)-binding superfamily. Representative structures of the center of this cluster highlight the structural similarity of three of the four subcategories (b), PDB IDs: 6hlf (NAD(P) First Half, (Nowotny et al., 2019), residues 1-62), 5tde (NAD(P) Second Half, (Hu et al., 2017), residues 566-623) and 7p0x (FAD First Half, (Fata et al., 2022), residues 284-344). One example of a FAD-RF Second half is shown lacking the minimal βαβαβ unit (PDB ID: 2VVL (Atkin et al., 2008), residues 301-326, and 435-495). Representative half structures from all other clusters can be found in **SI Appendix Fig. S2 and S3** for the FAD-binding and NAD(P)-binding Rossmann fold, respectively. β-strands within (b) are numbered by sequence order within the half structure, N- and C- indicate the N- and C-termini. For the FAD-RF second half, the domain insertion between β4-β5 had been removed during the analysis and are marked in the structure with a dotted line. **(c)** Representative diagram of the hypothetical C2 symmetry, if no divergent evolution had taken place. The first half stems from the native protein PDB ID: 1GV0, which was duplicated and turned 180° to produce the hypothetical second half. **(d)** The C2 pseudosymmetry, as it is found in modern NAD(P)-binding Rossmann fold proteins (PDB ID: 1GV0). Slight discrepancy in the position and length of the different structural elements differentiate it from the perfect symmetrical arrangement as found in (c). **(e)** The FAD-binding Rossmann fold (right, PDB ID: 2VVL) does not have recognizable symmetry of the two halves.

The high occurrence of strong structural alignment between the NAD(P) Second Half subdomain and the NAD(P) First Half verifies the suspected symmetry and is consistent with subdomain boundaries. The two half-subunits can be described as having a C2 pseudosymmetry with α-helices in equivalent positions on either side of the sheet (**Fig. 2c-d**), consistent with the previous study (Seya et al., 2026). The two halves are connected by another α-helix between β3 and β4 (**Fig. 1a,c**). These observations could further support the previously existing hypothesis that the full NAD(P)-binding fold emerged through a duplication of the first three β-strands. Interestingly, the existence of well-aligned structures is also observed for FAD First Half structures with those of the NAD(P) First Half structures within the similarity network (**Fig. 2a-b**), agreeing with previous studies that propose that both superfamilies originated from a single ancestral unit.

Importantly, however, the FAD Second Half structures cluster entirely separately (**Fig. 2a-b**), thereby breaking the symmetry observable in the NAD(P)-binding Rossmann fold (**Fig. 2e** vs. **2d**). Unlike the other three half-structures, the FAD-binding Second Half has only two β-strands, and the two α-helices are positioned on opposite sides of the β-sheet (**Fig. 1b,d** and **2e**). TM-align scores between the FAD Second Half and each of the other three subdomain groups were shifted toward lower values than the scores among the other three groups (**SI Appendix Fig. S4**).

In summary, we identified a C2 pseudosymmetry in the NAD(P)-binding Rossmann fold, which is not observable in the FAD-binding Rossmann fold (**Fig. 2d** *vs.* **2e**).

### 2. Conserved geometry facilitates the placement of the ADP-binding unit in the first half of the Rossmann fold

To further investigate the structural conservation of the three Rossmann fold halves, we sought to explore the internal geometry of the smaller βαβ subunits. The β1-α1-β2 unit is the functional unit of the two Rossmann fold superfamilies and contains the two main motifs of the fold: the glycine-rich sequence on β1 and the Asp/Glu residue on β2. Due to its conserved sequence motifs across superfamilies, this unit is also thought to be the ancestral unit of the Rossmann fold. We wanted to test whether there was a higher structural similarity or positional equivalence across different βαβ subunits of the halves, to assess whether the underlying geometry is more constrained by function (nucleotide cofactor-binding ability) or by architecture (inherent constraints of αβα-sandwiches). We therefore dissected the three halves into smaller βαβ subunits (**Fig. 3a**): the two phosphate-binding β1-α1-β2 subunits from both superfamilies, as well as β2-α2-β3 and β4-α3-β5 subunits from the NAD(P)-binding Rossmann fold, to function as a control. We measured various geometric features of the subunits (**Fig. 3b**, **SI Appendix Fig. S5**), including the angles and torsion angles between secondary structure elements. The features were analyzed both in isolation (**Fig. 3c**, **SI Appendix Fig. S6**) and in combination via Principal Component Analysis (PCA; **Fig. 3d**).

**Fig. 3:**
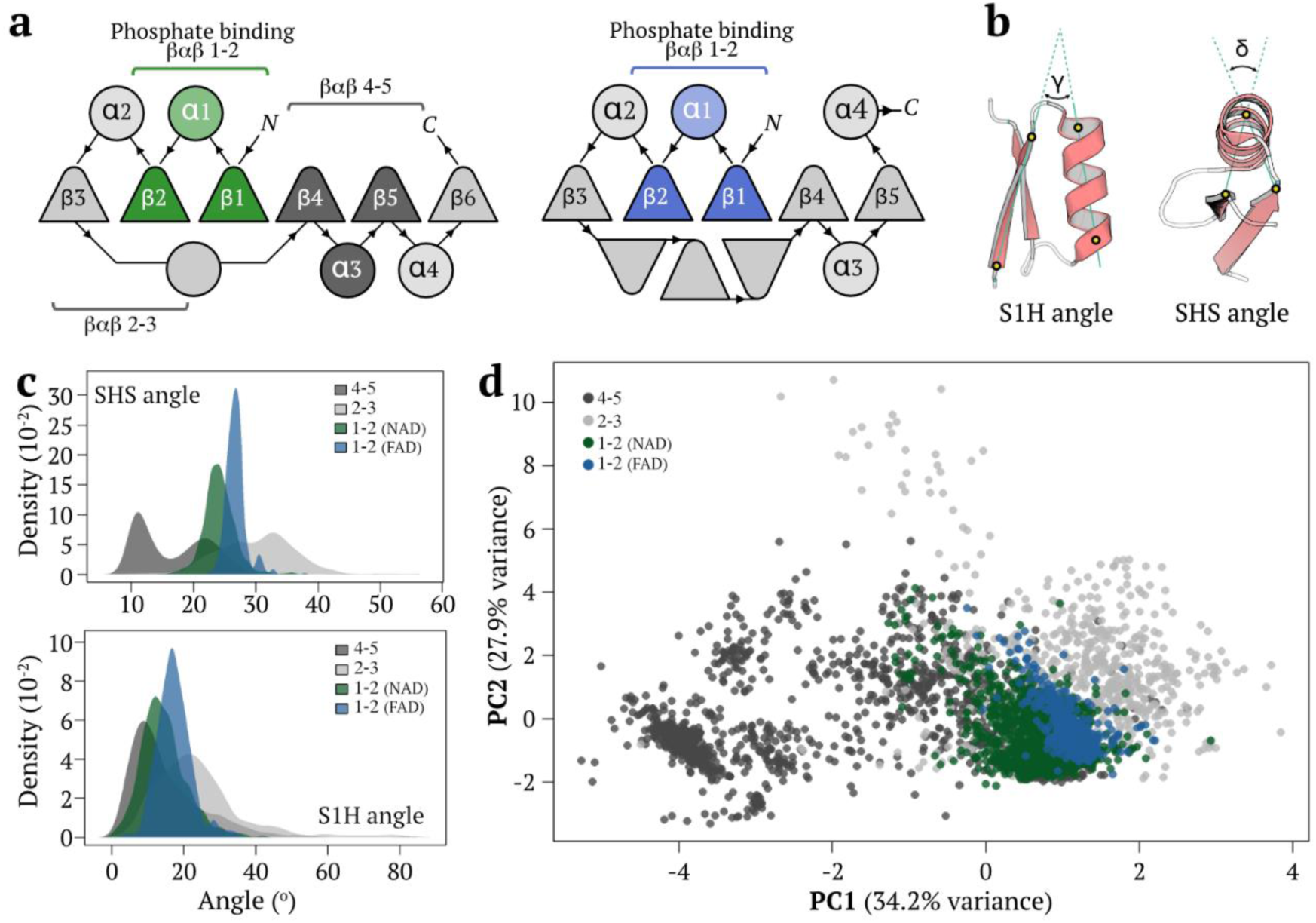
Conserved geometry facilitates the placement of the ADP-binding unit in the first half of the NAD(P)- and FAD-binding Rossmann fold. **(a)** Reference schematic for the different segments used within the analysis. Three segments are analyzed within the NAD(P)-binding Rossmann fold: The phosphate binding β1-α1-β2 (in green, n= 1374), and the control groups β2-α2-β3 (light gray, n= 669) and β4-α3-β5 (dark gray, n=1241). For the FAD-binding Rossmann fold only the phosphate binding β1-α1-β2 segment (blue, n= 458) is analyzed, as the insertions inhibit proper analysis of the equivalent control segments. β-strands and α-helices are indicated through triangles and circles, respectively. N and C mark the N- and C-termini. **(b)** Representation of two of the nine analyzed features: the β1-helix angle (S1H angle, γ) and the β1-helix-β2 angle (SHS angle, δ). Within the assigned secondary structure, vectors are calculated going through the centroid of the two or three terminal residues of the strands and helices, respectively. PDB ID: 2NTN (Poncet-Montange et al., 2007). **(c)** Comparison of the population distribution (Kernel Density Estimates) for two of the nine geometric features of the βαβ-region between NAD(P) and FAD superfamilies. The SHS angle is tightly constrained in both cofactor-binding segments (NAD(P): median 24.0°, IQR 22.7–25.5°; FAD: 26.7°, 25.8–27.5°), whereas the control segments are much broader (β2-α2-β3: 30.6°, 25.8–34.0°; β4-α3-β5: 15.8°, 10.9–21.9°, bimodal). In contrast, the S1H angle distributions overlap substantially across all four groups (pairwise KDE overlap 52–77% vs. 14–42% for the SHS angle; **SI Appendix Table S2**). Descriptive statistics and population distributions for all nine features can be found in the **SI Appendix Table S1, and Fig. S6**. **(d)** Principal Component Analysis (PCA) based on all 9 features. The variation of the FAD-binding β1-α1-β2 segment forms a subset of that of the NAD(P)-binding β1-α1-β2 segment (highest symmetric overlap of all pairs, 37%; 92% containment across PC1-PC2), while the two control groups overlap less with both. Each point represents a single analyzed βαβ-segment. (PCA loadings and pairwise comparison can be found in **SI Appendix Table S3 and S4**).

Our analysis showed that the first β1-α1-β2 subunits of the FAD- and the NAD(P)-binding Rossmann fold were the most similar in geometry. We observed largely overlapping distributions (ranging from 31.7% (S2H top distance) to 85% (S1H twist), average: 62.6%) between the two groups, with the NAD(P)-binding family consistently showing a broader distribution (**Fig. 3c, SI Appendix Table S2**). Additionally, the NAD(P)- and FAD-binding segments show the highest symmetric overlap of all the segment pairs in PC1-PC2 space (37% vs. 10–27%, **Fig. 3d**). This overlap is largely limited by the narrower spread of FAD, and most of the variation of the FAD geometry represents a subset of the NAD(P) conformational landscape: 92% of FAD-binding geometries fall within the 95% density region of the NAD(P)-binding Rossmann fold **(SI Appendix Table S4).**

In contrast, the other βαβ-units occupied larger regions of geometric space in the PCA and overlapped less with the NAD(P)- and FAD-binding groups (**SI Appendix Table S4**). Similarly, they tend to show stronger variation in each analyzed feature than the β1-α1-β2 subunits, with less pronounced peaks and higher standard deviation (see **SI Appendix Table S1**). However, the median for some parameters, such as the “S1H bottom distance”, remained similar across all groups (see **SI Appendix Fig. S6**) suggesting that the fold architecture of the αβα-sandwich constrains certain geometric parameters.

Therefore, highly conserved internal geometry is only found in the β1-α1-β2 subunit of the NAD(P)- and FAD-binding RF superfamilies. This structural homology is consistent with results from deep homology search tools, such as HH-suite, which detect homology in the primary sequence of the first βαβ subunits of the two superfamilies (**SI Appendix Fig. S7**). Moreover, previous publications have shown that the variation of glycine rich motif sequences between the two superfamilies overlaps, with members of both superfamilies presenting the GxGxxG pattern in their phosphate-binding loop (Dym & Eisenberg, 2001; Kleiger & Eisenberg, 2002). This further suggests that a difference in the glycine motif alone does not dictate cofactor specificity between NAD and FAD. Our results suggest that the internal geometry allows the precise placement of the motifs on the β1-α1-β2 subunit. Next, we will explore how this precise placement may shape the evolutionary fate of cofactor binding between the two superfamilies.

### 3. Distinct cofactor binding mode encoded in the second half of the Rossmann fold

In the previous section, we found that the first half, and specifically the geometry of the first βαβ subunit of the Rossmann fold, has been preserved across the two superfamilies. Our results support the widely accepted hypothesis that the first βαβ segment serves as the ancestral binding unit for the ADP moiety of the Rossmann fold (Lupas et al., 2001). However, when it comes to the rest of the fold, the positioning and binding mode of the two nucleotide cofactors vary drastically (**Fig. 4a-c**).

**Fig. 4:**
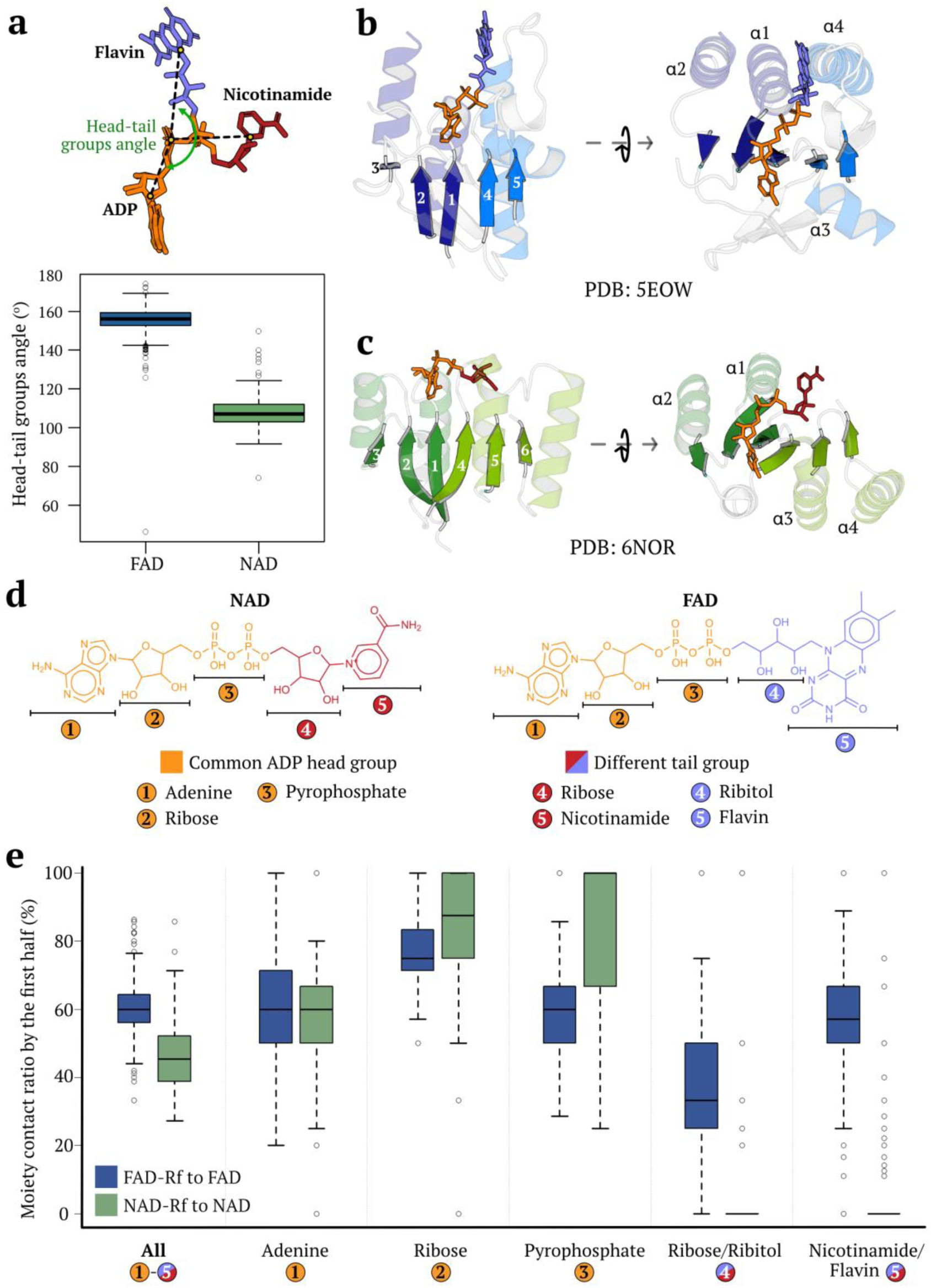
Difference in fold symmetry influences cofactor binding mode of Rossmann fold superfamilies. **(a)** Difference in the active moiety positioning between FAD-binding and NAD(P)-binding Rossmann fold proteins. Top: Cofactor conformation angles (ε) are calculated from three atom positions (N9A (Adenine moiety), PA (phosphate moiety), and N1N (nicotinamide moiety) or N10 (flavin moiety) for NAD and FAD, respectively) of the nucleotide cofactors bound within the NAD(P)-binding and FAD-binding Rossmann fold domains. Bottom: Distribution of cofactor conformation angles (ε) for NAD bound in NAD(P)-binding (n= 441) and FAD bound in FAD-binding Rossmann fold domains (n= 469). **(b)** Representative structure of FAD bound in FAD-binding Rossmann fold from front and top view to highlight cofactor positioning. The main structural elements of the two half subdomains are colored in dark and light blue for the first and second half, respectively. PDB ID: 5EOW (Hicks et al., 2016). **(c)** Representative structure of NAD bound in NAD(P)-binding Rossmann fold domain from front and top view. The main structural elements of the subdomain halves are shown in dark and light green for the first and second half, respectively. PDB ID: 6NOR (De Araújo et al., 2019) **(d)** Common and distinct moieties of the nucleotide cofactors NAD+ and FAD. Both cofactors share a common ADP head group (Adenine, ribose, pyrophosphate in orange), while presenting a different tail group (ribose, nicotinamide for NAD+ in red, and ribitol and flavin for FAD in purple). **(e)** Relative participation of the domain halves in the binding of each cofactor moiety. Relative participation is measured as the ratio of residues contacting each moiety (within 4 Å of the moiety) in the first half compared to the total contact residues for that moiety. “All” considers all residues contacting the cofactor, independent from moiety. The ribitol (FAD-binding) and ribose (NAD-binding), as well as the flavin (FAD-binding) and nicotinamide (NAD-binding) moieties are considered positional equivalents and therefore compared to each other. Only residues within the previously assigned first and second halves were considered for this analysis, contacting residues present within domain insertions or the β3 -β4 connection were not counted. For the analysis of (a) and (e), structures were considered if they contained the chemical component IDs FAD, FAS, or FDA for the FAD-binding fold, and NAD, NAI, NAJ, or NAX for the NAD(P)-binding fold. NADP bound in NAD(P)-binding Rossmann fold domains assumes similar cofactor conformation and contact residue patterns, but was omitted from the main text for simplicity. Output for (a) and (e) including NADP cofactor bound in NAD(P)-binding proteins can be found in the **SI Appendix as Fig. S8 and Fig. S9**, respectively.

To quantify distinct binding modes of the two cofactors, we isolated the positions of the bound cofactors, NAD bound in NAD(P)-binding proteins and FAD in FAD-binding proteins, from PDB structures. By calculating vector lengths between specific atoms, we measured the angles of the bound cofactors relative to the adenine head, the phosphate, and the nicotinamide/flavin tail group (**Fig. 4a**). Our analysis revealed that the difference in the angles of the bound cofactor was highly significant between the NAD and FAD binders (**SI Appendix Table S6)**. FAD tends to be bound in an elongated state (mean ε_FAD_ 155.5° ± 8.3°, n= 469; **Fig. 4a, SI Appendix Table S5**), with the flavin group protruding further along the β1-to-α1 line within the binding pocket (**Fig. 4b**). Conversely, NAD in NAD(P)-binding proteins typically exhibits sharper angles (mean ε_NAD_ 107.8° ± 7.1°, n= 441; **Fig. 4a, SI Appendix Table S5**), with the nicotinamide group directed toward the second half of the Rossmann fold (**Fig. 4c**). The active site of the nucleotide cofactor (nicotinamide and flavin groups) is therefore bound by different areas of the protein fold.

When examining what area of the fold (first vs second half) binds which moiety of the cofactor, this difference becomes even more obvious (**Fig. 4d-e**). Here, we compared all residues that can interact with and bind the nucleotide cofactor based on distance (within 4 Å) and classified them according to whether they were positioned in the first or second half. We found that the moieties within FAD are not strongly categorized as first- and second-half binding; both halves participate in binding to each moiety (**SI Appendix Table S7**). On the other hand, NAD showed a stricter binding mode within its halves. For the ribose and the pyrophosphate that are part of the ADP moiety, there is a stronger preference for first-half residues. The second ribose and the nicotinamide at the tail of the nucleotide cofactor, however, are almost exclusively bound by the second half. Therefore, the tail group is the determinant in the distinct cofactor binding mode, whose interaction is provided by the second half of the Rossmann fold.

### 4. The second half determines the fold symmetry and facilitates the binding of different cofactors

In the previous section, we found that the mode of cofactor binding is different between the two superfamilies. This difference seems to be directly tied to the presence or absence of the C2 pseudosymmetry within the structures and positioning of the structural elements.

In both superfamilies, β4 and β5, as well as the residues following them, are directly involved in the binding of the nucleotide cofactors, as indicated by the conservation of certain positions (**Fig. 5**). The differences, both in binding and in symmetry, are associated with the positioning of the α-helices in both folds. In the FAD-binding Rossmann fold, when the fold is divided along the main β-sheet, three helices (α1, α2, and α4) are located on one side of the sheet, with a single helix (α3) remaining on the opposite side (**Fig. 5a**). Due to the elongated structure of the FAD cofactor, the asymmetrically positioned last helix (α4) of the second half sits directly underneath the flavin tail, making it central to cofactor binding and function (**Fig. 4b**). This helix also shows stronger sequence conservation (**Fig. 5b**), underlining the importance of this secondary structure. Consequently, unlike in the NAD(P)-binding fold, both halves of the FAD-binding fold are positioned in proximity to each cofactor moiety (**Fig. 4b, e**). The remaining helix on the opposite side of the sheet, α3, is too distant to participate in the cofactor binding (**Fig. 4b**) and neither its position nor sequence is strongly conserved (**Fig. 5b**).

**Fig. 5:**
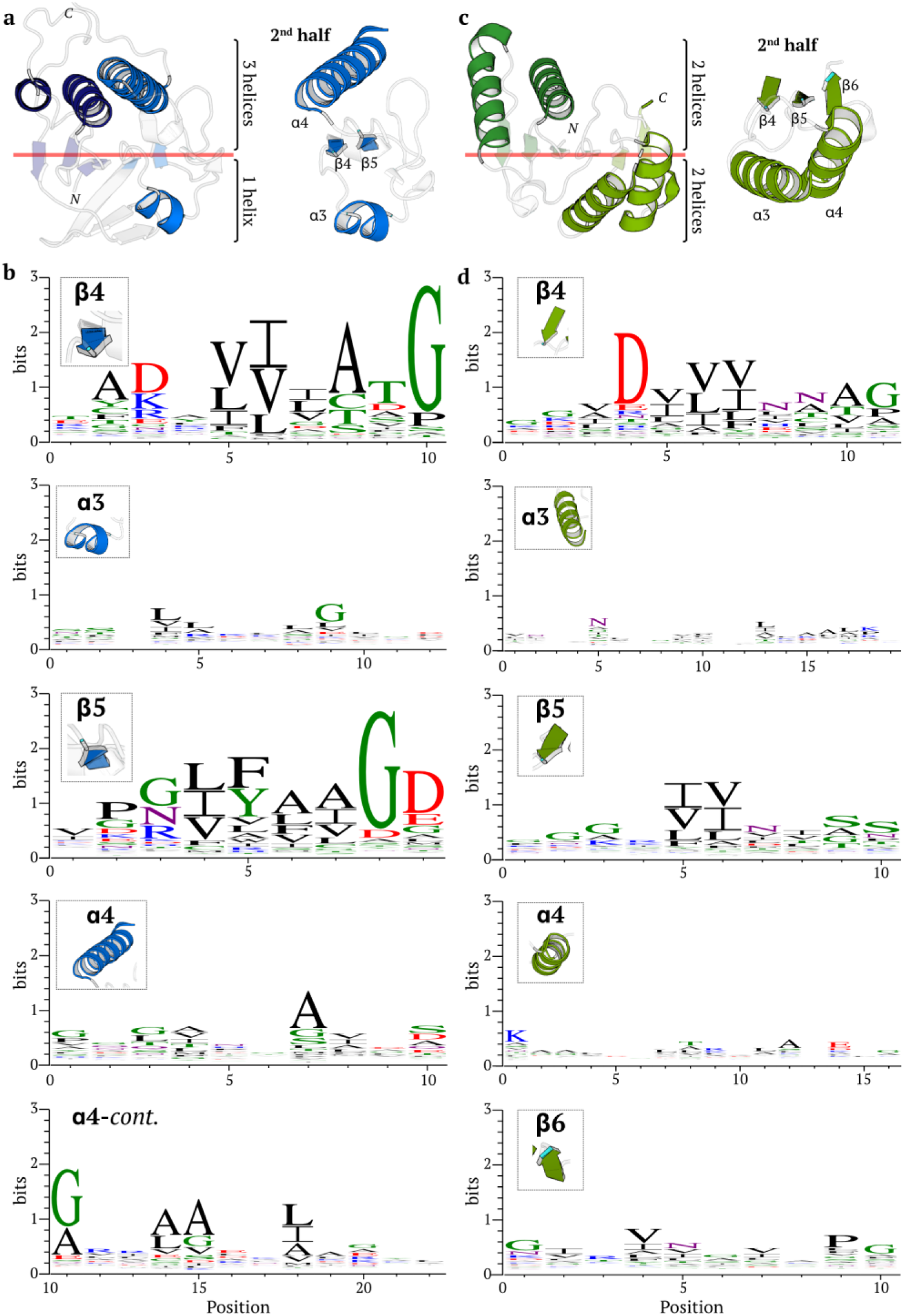
Variation of sequence conservation within secondary structure elements of the second half of the Rossmann fold. **(a and c)** Representative structures of the FAD-binding (a) (PDB ID: 2CVJ) and NAD(P)-binding (c) (PDB ID: 1GV0) Rossmann fold domains. The FAD-binding fold has an asymmetric distribution of α-helices on either side of the main β-sheet, while the NAD(P)-binding fold has two α-helices on either side. **(b and d)** Sequence logos for each second half structural elements for the FAD-binding (b) and the NAD(P)-binding Rossmann fold (d). For each superfamily, the sequence conservation for the following secondary structure elements within the second half is analyzed: FAD: β4 (n= 499), β5 (n= 450), α3 (n= 318), and α4 (n= 425); NAD(P): β4 (n= 1790), β5 (n= 1815), β6 (n= 1762), α3 (n= 1481), and α4 (n= 1243). Due to low sequence similarity of the Rossmann fold, sequence alignment was made based on the structural alignment (see Methods). Residues are colored by amino acid chemistry (Polar (G, S, T, Y, C) is green, neutral (Q, N) is purple, basic (K, R, H) is blue, acidic (D, E) is red, and hydrophobic (A, W, F, L, I, M, V, P) is black). The y-axis shows information content in bits. Sequence logos were made using WebLogo (Crooks et al., 2004).

In contrast, the NAD(P)-binding Rossmann fold retains C2 pseudosymmetry, with three β-strands in each half and two helices on either side of the sheet (**Fig. 5c**). The symmetry underlies a fundamentally different binding strategy: each half of the fold is predominantly responsible for the binding of half of the nucleotide cofactor (**Fig. 4e**). Here, the nicotinamide tail is nearly exclusively bound by the second half of the fold, via the β-strands (**Fig. 4e**). Neither α-helix shows sequence conservation (**Fig. 5d**), nor are they positioned close enough to NAD(P) to support active binding (**Fig. 4c**). Even though the α-helices do not directly engage in cofactor contact, the symmetric arrangement of the β-strands they support is essential for coordinating the nicotinamide binding, and any disruption to this symmetry would be expected to impair binding.

### 5. Emergence of distinct insertion hotspots that retain the fold symmetry

After identifying that the binding mode differs between the NAD(P)- and FAD-binding Rossmann folds, we hypothesized that symmetry, or lack thereof, influences the fold’s evolvability. Specifically, we examined the insertion hotspots found across the members of the two superfamilies. We prepared a structural alignment of all unique domains within each superfamily and identified the conserved residues of the core secondary structure elements. As the loop regions between secondary structures are not positionally conserved within the superfamilies, measuring the modal length between consecutive core elements and designating an insertion when the actual length within in a domain exceeded this length by more than 5 residues, allowed for more robust analysis across different structural alignments. The modal length between two consecutive structural elements, or an element and the terminus, was defined as the most common length at or below the median (**SI Appendix, Table S9**). Using this basis, the prevalence and length of these insertions across the canonical Rossmann fold structures were analyzed (**Fig. 6, SI Appendix Fig. S10 and S11**).

**Fig. 6:**
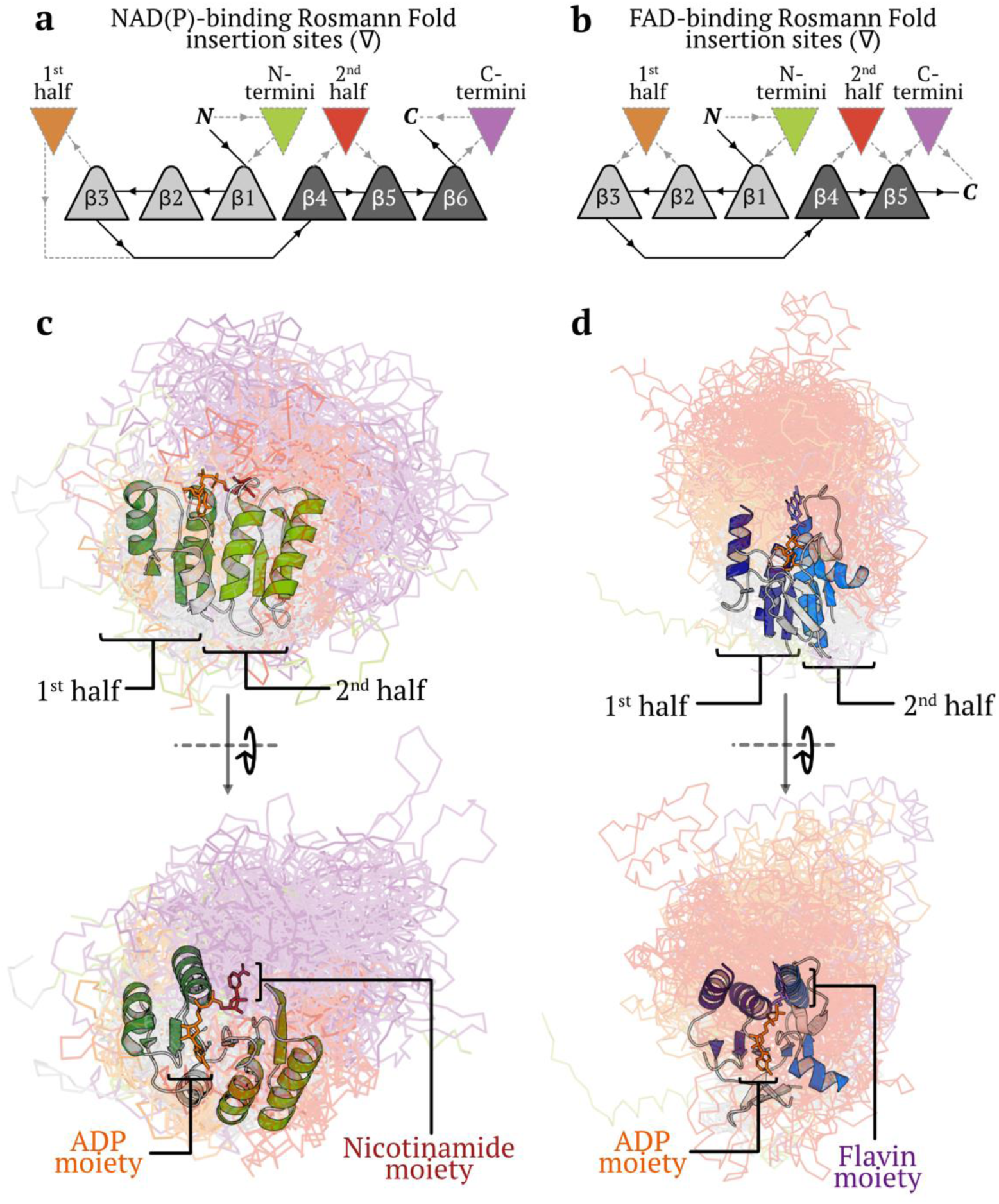
Insertion patterns within representative structures show the difference in placement and length of insertions between the NAD(P)- and FAD-binding Rossmann fold superfamilies. **(a – b)** Schematic representation of possible insertions within the NAD(P)-binding (a) and FAD-binding (b) Rossmann fold. In both folds, insertions can be present at the terminal regions at both the N- (green triangle) and C-termini (purple) of the domain. Additionally, insertions can be present internally, with the most common insertion in the first half (light gray, β1 - β3) of the NAD(P)-binding Rossmann fold being between β3 and the connection α-helix, and between β2 and β3 in the FAD-binding Rossmann fold (orange). In the second half (dark gray, β4 -β5/6), insertions are commonly present between β4 and β5 in both superfamilies (red). These schematics only show the β-strands for clarity. The descriptive statistics of insertion presence between the main secondary structural elements of interest can be found in the **SI Appendix Table S8**. **(c and d)** Visualization of the position of all insertions within the NAD(P)-binding (c) and FAD-binding (d) Rossmann fold domains. Figure shows the superposition of representative structures chosen from separated clusters from a structural similarity network (n_NAD(P)_= 50, n_FAD_= 18, **SI Appendix Fig. S13**). Insertions were defined as regions between core secondary structure elements, or at the N- or C-terminus, whose length exceeded the modal length of that region by more than 5 residues. The modal length was defined as the most common length at or below the median across all domains in the superfamily. All insertions present internally are colored either orange if present in the first half, or red if present in the second half. Terminal insertions are colored in green if present between the first residue at the N-terminus and the first structural element, or purple if present between the last structural element and the last residue of the domain at the C-terminus. Residues not part of an insertion are colored in gray. The reference structures from the structural alignments were overlaid as an opaque cartoon (NAD(P) reference= 3qsg (Michalska et al., 2011), FAD reference = 7br0 (Tsunematsu et al., 2021)) along with their cofactors with the shared ADP moiety colored in orange, and the nicotinamide and flavin group in red and purple, respectively.

The resulting data showed that the FAD and NAD(P)-binding superfamilies have different insertion patterns. For the NAD(P)-binding Rossmann fold, larger insertions accumulated mostly around the terminal regions of the domain (97% of insertions over 50 aa are positioned at the terminal regions), while internal insertions were common but short (median length of 11 aa) (**Fig. 6a, c** and **SI Appendix Table S8**). Most long inserted elements were present around the C-terminus of the fold (**Fig. 6c** – purple) (present in 89.6% of domains, median length 66 aa), often giving rise to the characteristic seventh β-strand (**SI Appendix Fig. S10 and S11**). Internal hotspots of short insertions were present around the third β-strand of the first half (present in 42.0% of domains, median length of 7 aa; **Fig. 6c** – orange), which often extended the main β-sheet by one or two strands in the first half (**SI Appendix Fig. S12**), as well as in the second half by extending the β4/5 strands and α3/4 (median insertion length of 16 aa and 15 aa). The position of the main structural elements was conserved across all representative structures, thereby preserving the overall symmetry of the fold.

For the FAD-binding Rossmann fold, while long insertions do commonly occur at the C-terminus, the majority were present internally between core secondary structures (81% of insertions over 50 aa are present internally, **SI Appendix Fig. S10 and S11, Table S8**). The main hotspot for large insertions lies between β4 and β5, before or after the α3 helix (present in 88.6% of domains, median length of 129 aa, **Fig. 6d** -red). This region contains insertions of full-length domains in most FAD-binding Rossmann fold proteins and ECOD lists five domain families inserted at this site, the most common being the FAD-linked reductases or a second, duplicated FAD-binding Rossmann fold. The α3’s unique placement away from the active site around the flavin moiety seems to allow accommodation of large structural variations. An additional main hotspot for large insertions is found between β2 and α2 (**Fig. 6d** – orange, **SI Appendix Table S8**), where 74% of structures contain long insertions of up to 314 aa (median length of 58 aa) and are considered part of the FAD-binding Rossmann fold domain. Repeating the structural alignment with three other reference structures per group gave largely consistent results in the insertion analysis (**SI Appendix Tables S9 and S10**).

For both domain superfamilies, the insertions are often present around the tail moiety of the cofactor. In the FAD-binding fold, the insertions present between the second and third β-strand complement those between the fourth and fifth β-strands to cover the space around the flavin moiety (**Fig. 6d –** orange and red insertions). In the NAD(P)-binding fold, C-terminal insertions of the fold can interact with the nicotinamide moiety, which is positioned near to the second half of the fold (**Fig. 6c** - purple).

### 6. Non-canonical NAD-binding: the case of duplicated asymmetric Rossmann fold

Interestingly, in nature, the asymmetric FAD-binding Rossmann fold has evolved further to re-establish symmetry (**Fig. 7**). Within one branch of the superfamily, the domain inserted between β4 and β5 is itself another FAD-binding Rossmann fold, classified as the same topology group in ECOD. This additional domain likely emerged through duplication and fusion of the FAD-binding Rossmann fold, followed by an exchange of the fifth β-strand between the two folds. While the fold is permuted with the strand order now following 4-3-2-5-1, the geometric position of the structural elements remains the same as in the canonical fold (**Fig. 7a-b**). The two domains are superimposable and share a similar topology (**Fig. 7b,d**). Moreover, the fold has evolved the ability to bind NAD(P), bringing the active moieties of the two cofactors into proximity (**Fig. 7a,c**).

**Fig. 7:**
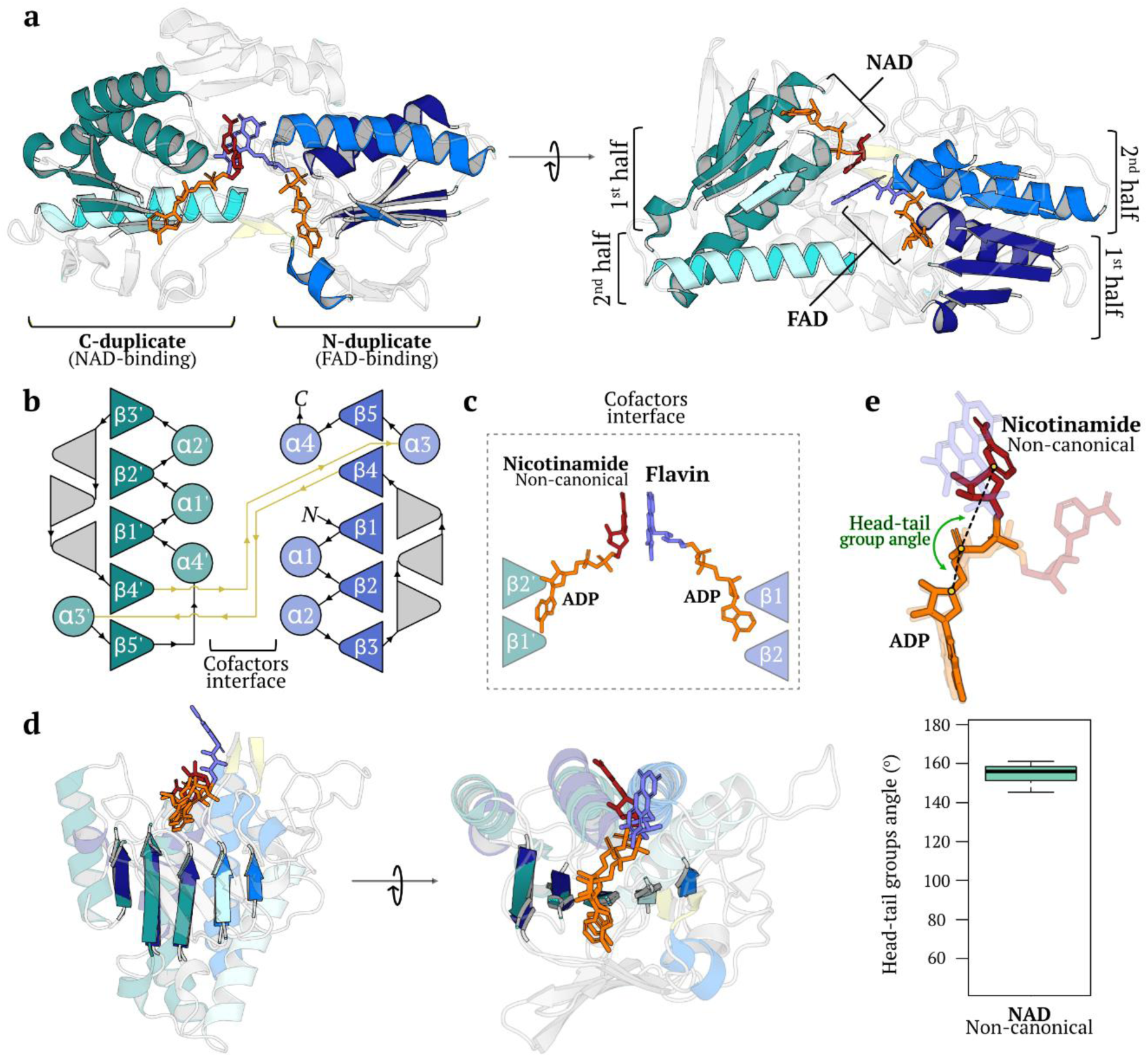
NAD(P) bound within the non-canonical FAD-binding Rossmann fold adopts the conformation of FAD bound in canonical FAD-binding Rossmann fold domains. **(a)** Representative structure of a protein with two FAD-binding Rossmann fold domains, one canonical (N-duplicate, blue) and one non-canonical (C-duplicate, turquoise). Unlike the canonical fold, the non-canonical FAD-binding Rossmann fold binds NAD or NADP (orange and red), instead of FAD (orange and purple) in its structure. The two halves are indicated through darker (first half) and lighter (Second half) versions of the color. **(b)** The non-canonical FAD-binding Rossmann fold is inserted between β4 and β5 of the canonical fold and the topology mirrors that of the canonical fold. However, the non-canonical fold is permuted, where the first β-strand in sequence order is in the position of the canonical β5 and a strand order of 4-3-2-5-1. As the arrangement in space of the structural elements of the non-canonical fold strongly resembles that of the canonical fold, within this figure and in the text, we will refer to the β-strands by their corresponding position in the canonical fold (β1′ - β5′, α1′ - α4′). **(c)** The nucleotide cofactors of the duplicated FAD-binding Rossmann fold domains are positioned in a way where the reactive moieties interact through pi-stacking of their aromatic rings. This allows the exchange of electrons across the two nucleotide cofactors. **(d)** Superposition of the canonical and non-canonical Rossmann fold shows the structural similarity and position of structural elements, as well as similarity in the position of the nucleotide cofactors. **(e)** NAD bound in non-canonical FAD-binding Rossmann fold proteins assumes the cofactor conformation of FAD in the canonical FAD-binding Rossmann fold, not that of NAD in canonical NAD(P)-binding domains. Analysis was done using the same methodology as in section 3, with the atoms measured to determine the head-tail group angle (ε) being the same as in canonical NAD-binders (N9A, PA and N1N, n= 19). The full comparison between the cofactor conformation of all different groups, including NAD and NADP bound in non-canonical FAD-binding Rossmann fold domains, can be found in **SI Appendix Fig. S8**. All figures a-e were made using the PDB ID: 5KMS (Blaza et al., 2017) as a reference structure.

We compared the cofactor binding angles between the canonical and non-canonical folds by replicating the results from **Fig. 4**. We again isolated the structures of the nucleotide cofactors from the PDB, but this time we analyzed a third category: NAD bound by non-canonical (NC) FAD-binding Rossmann fold proteins (NC FAD-binding Rossmann fold). Critically, the binding mode of NAD in the NC FAD-binding Rossmann fold adopts elongated angles matching those seen in canonical FAD binders rather than the sharp angles observed in canonical NAD-binders (mean εNAD_NC FAD-RF_ = 154.6° ± 4.5°, n= 19; **Fig. 7e, SI Appendix Fig. S8, Table S5**). The two groups differed by less than 1° (Δ = 0.9° [95% CI –1.4 to 3.2], Cohen’s d = 0.11, p = 0.425, **SI Appendix Table S6**), suggesting that the FAD-like conformation was largely conserved. In stark contrast, the conformation of NAD bound in NC FAD-binding Rossmann fold was markedly different from those bound in canonical NAD-binders (Δ = -46.8° [95% CI -44.5 to -49.0], Cohen’s d = -6.70, p < 0.001; **Fig. 7e**), projecting perpendicular to the Rossmann fold rather than adopting the sharp turn characteristic of canonical NAD-specific binding sites. These results are consistent with the binding mode being shaped by fold context rather than cofactor identity alone.

When exploring the insertion pattern across all members of the non-canonical FAD-binding Rossmann fold, we find that the pattern resembles that of the canonical FAD-binding Rossmann fold, rather than that of the canonical NAD(P)-binding fold. For this analysis, we compare the equivalent regions of the two folds and their insertion levels. We found that insertions between β2′ and α2′ were not as common as in the canonical fold (present in 9.4% in NC FAD-binding Rossmann fold, 74.0% in canonical FAD-binding Rossmann fold) (**SI Appendix Table S8**). However, this remained the only region with insertions exceeding 20 aa, reaching up to 85 aa, confirming that this area continues to be able to tolerate large insertions as in the canonical fold. As the NC FAD structure is permuted with the fold starting with β5′ and ending with β4′, the insertions here cannot be quantified in the same way as in the canonical fold. The use of this region as the new terminus of the domain itself, however, demonstrates that it can tolerate large structural variation. On the other hand, the NC FAD-binding Rossmann fold does not contain the typical hotspots seen in the NAD(P)-binding Rossmann fold, namely before or after β3 (present in 2.3% and 0.0% in NC FAD-, 3.9% and 0.2% in FAD-, and 28.8% and 42.0% in NAD(P)-binding RF). In this duplicated FAD-binding domain case, our results suggest that both the insertion pattern and cofactor binding mode depend more on the underlying fold architecture than on the conformational ensemble of the nucleotide cofactor.

## DISCUSSION

In this study, we set out to determine the relationship between symmetry and evolvability by comparing the symmetric NAD(P)-binding and the asymmetric FAD-binding Rossmann fold. We found that the structurally and geometrically similar first half binds the ADP moiety, while the second half differs in how it positions the nucleotide cofactor. This difference in binding was accompanied by distinct insertion patterns: in the NAD(P)-binding fold, long insertions were largely confined to the C-terminus; however, in the FAD-binding fold, the majority of long insertions occurred internally. These patterns fit the scaffold-polarity framework, where in the symmetric fold, both halves contribute to cofactor binding, which restricts internal insertions, whereas in the asymmetric fold, structural elements that do not contact the cofactor, such as α3, provide positions that can accommodate large domain insertions.

The large insertions present in both superfamilies often occupy the space close to the reactive moiety of the cofactor (e.g. flavin in FAD and nicotinamide in NAD), even when the insertion point is further away. The primary function of the Rossmann fold in oxidoreductases is to bind the cofactor and place it to facilitate the electron transfer to the substrate (Hanukoglu, 2017; Raanan et al., 2020). Insertions near the nicotinamide and flavin moieties could therefore affect the function of the protein. This raises the question of whether the difference in insertion patterns is caused by the difference in fold architecture, or the cofactor’s conformational ensemble. We indirectly address this question by exploring the exceptional case of NAD(P) being bound by the asymmetric FAD-binding Rossmann fold. We find that both cofactor conformation as well as insertion patterns resemble that of the canonical FAD-binding fold, rather than that of the canonical NAD(P)-binding Rossmann fold, despite inherent differences in the cofactor chemistry. Notably, the non-canonical domain is itself a large insertion at a common hotspot and has switched cofactor specificity, suggesting that insertion tolerance can open routes to new functions. Nonetheless, symmetry, the positioning of the reactive moiety and cofactor chemistry are difficult to disentangle in protein folds with a shared evolutionary history as is the case for the canonical and non-canonical Rossmann fold. This further raises the question of the scope of symmetry and evolvability beyond the two superfamilies analyzed here. We suggest expanding the analysis to further Rossmann-like and other superfamilies to test whether the link between symmetry and insertion patterns remains consistent.

In terms of the evolutionary pathway of the two Rossmann fold superfamilies, our results are consistent with the emergence of the full NAD(P)-binding Rossmann fold through a duplication of the first three-stranded unit. However, our data do not resolve how the asymmetric FAD-binding fold arose. One scenario is the emergence of the FAD-binding fold from the six-stranded unit, which would suggest that the symmetry was broken either through an insertion or through the repositioning of the fourth α-helix. While symmetry is a common architectural theme within the protein universe, breaking of symmetry through deletion or insertion of additional secondary structure elements has been reported in other protein families (Kim et al., 2010). Such cases show that insertions far from the functional site can break an ancestral symmetry, as proposed here for the FAD-binding fold. The other scenario is that the three-stranded unit is the ancestral unit of both Rossmann fold superfamilies, and the full FAD-binding fold arose through the addition of an unrelated second half, either through the gradual addition of secondary structure elements or fusion to another subdomain. In this case, asymmetry would have been introduced into the fold along with the second half. As the point of divergence of the two domain superfamilies likely lies before LUCA, distinguishing these scenarios remains an open question that requires approaches beyond the scope of this manuscript. Furthermore, without historical context, insertions and deletions can be difficult to distinguish in modern proteins, and we assumed that all regions exceeding the modal length were caused by insertions. It would therefore be interesting to test the tolerance of deletions in natural proteins or insertions in de novo designed proteins throughout different symmetry contexts.

We believe this research may also be relevant to future protein design. Designing internal symmetry in *de novo* structures is often favored, as it enables greater robustness and reduced computational complexity (Blaber et al., 2012; Fortenberry et al., 2011; Yadid & Tawfik, 2007). However, when aiming to perform directed evolution experiments, the initial design might limit future insertion and deletion sites. Whether symmetrical designs limit subsequent evolution of designed proteins remains to be tested; however, based on this work, we suggest that the evolvability of the starting scaffold may be worth considering when deciding between symmetrical and asymmetrical designs.

## METHODS

### Dataset curation and sequence origin

All analyses were performed on a database of PDB (Berman et al., 2000) structures and sequences of FAD and NAD(P)-binding proteins derived from ECOD (Cheng et al., 2014) (v. 20230522). All PDB structures belonging to the NAD(P)-binding Rossmann fold T-group from ECOD (2003.1.1.) and the FAD-NAD(P)-binding Rossmann fold T-group from ECOD (2003.1.2.) were compiled. For simplicity, we refer to the 2003.1.2. T-group as the “FAD-binding Rossmann fold”, as all structures from this T-group that bind NAD(P) belong to the non-canonical fold. Redundancy from near-identical structures was eliminated through clustering with CD-HIT at 99% identity (Fu et al., 2012; Li & Godzik, 2006), resulting in a database of 1780 structures for NAD(P)-binding, and 493 for FAD-binding proteins (CD-HIT parameters: -c 0.99, word size 5). From the full-length structures, we built separate databases for domain-only structures, excluding additional N- and C-terminal domains as designated by ECOD (Domain count: n_NAD(P)_= 1829 and n_FAD_= 678). Two versions were established either excluding or including domains inserted within the main Rossmann fold domain. Non-canonical FAD-binding Rossmann fold domains were identified as domains for which an ECOD-assigned FAD/NAD(P)-binding Rossmann fold domain lies within the residue range of another such domain. These domains were also assigned their own category (Domain count: n_NC FAD-RF_= 171). Redundancy of domains existing on multiple chain copies was removed if there was ≥95% identity over ≥80% overlap.

### Structural comparison of protein subdomains

For the main structural analysis, the database of extracted domains excluding inserted domains was used. For structures containing multiple Rossmann domains on a single chain, each domain was treated as a separate entity and labeled sequentially (e.g., pdbcode_1, pdbcode_2). The Rossmann fold domain was then systematically divided into two distinct halves, a First Half (N-terminal) and a Second Half (C-terminal), using a Python script (available on GitHub (Magnus, 2026)) for each ECOD domain. The beginning of the First Half and the end of the Second Half were equated to the ECOD defined domain boundaries. The two halves were designated through the relative positioning of the pivot connector, the α-helix (NAD(P)-binding Rossmann fold) or β-sheet (FAD-binding Rossmann fold) that connects β3 and β4 in the canonical folds. The end of the First Half was defined as 2 residues downstream of the termination of the last parallel β-strand before the pivot. The beginning of the Second Half was defined as 2 residues upstream of the subsequent β-strand after the pivot. All ATOM and HETATM lines of residues falling within the boundaries of the defined region were extracted into new files and labeled according to subcategory type (NAD(P)_First, NAD(P)_Second, FAD_First, FAD_Second). Resulting half-structures were manually inspected and if necessary edited to ensure accurate residue boundary designation. Structural similarity of the isolated halves was assessed using an all-versus-all TM-align comparison (Zhang, 2005). From the resulting TM-align files the protein IDs and TM-scores were extracted, if multiple TM-scores were present the mean TM-score was calculated, and a matrix with the pairwise TM-scores and associated IDs was returned. The matrix was transformed into a pivot table, and all structural similarity links were filtered, retaining only pairs with a TM-score that exceeded a predefined threshold (0.6 in main text figure). The filtered network was imported into Cytoscape (Shannon et al., 2003) (version 3.9.1.) and nodes were colored by subcategory. To visualize the change of number of edges between subcategories throughout different TM-align thresholds, nodes in the network were separated by subcategories and the layout of nodes was kept consistent while thresholds of edges were changed (**SI Appendix Fig. S14**). To assess the underlying structural relatedness between subdomains irrespective of the network threshold, all pairwise TM-scores were grouped by subcategory pair and their distributions displayed as kernel density plots (**SI Appendix Fig. S4**).

### Geometric analysis of the glycine-rich βαβ segment

The N-terminal βαβ-segment was extracted from all FAD- and NAD(P)-binding Rossmann fold domains computationally using a Python script (published on GitHub (Magnus, 2026)). The script defined the β1-α1-β2-segments as follows: The start was marked as one residue upstream of the first β-strand following the ECOD domain start; the end was defined as one residue downstream of the second β-strand that is positioned on the same β-sheet as the first. For the β2-α2-β3 and β4-α3-β5 reference segments, the start was defined as one residue before β2 and β4, and the end as one residue after β3 and β5, respectively. Extracted structures were confirmed manually and, if necessary, edited to ensure structural fidelity. Secondary structure annotations were then standardized across all structures using mkDSSP (Hekkelman et al., 2025; Kabsch & Sander, 1983; Touw et al., 2015). Structures lacking secondary structure annotation for either of the β-strands or the α-helix were disregarded in the analysis. Final counts per segment are β1αβ2_FAD_: 458, β1αβ2_NAD(P)_: 1374, β2αβ3_NAD(P)_: 669, and β4αβ5_NAD(P)_: 1241. Nine geometric features (defined in **SI Appendix Fig. S5**) were calculated from Cα coordinates using a Python script (available on GitHub (Magnus, 2026)). Feature outputs per structure were compiled and statistical analysis was performed in R (version 4.5.3.; R Core Team, 2026) using RStudio (version 2026.01.1). Twist angles were expressed on a 0– 360° scale to avoid the discontinuity at ±180°. Descriptive statistics for each feature and segment group were calculated after removal of missing values (**SI Appendix Table S1**). Feature distributions were estimated by Gaussian kernel density estimation, and the overlap between segment groups was calculated as the shared area under their density curves (**SI Appendix Table S2).** Principal component analysis (PCA) using singular value decomposition was performed on all nine features after scaling each to unit variance to assess feature covariance and cluster separation. Segment groups were compared pairwise in PC1–PC2 space by MANOVA (Pillai’s trace), with Benjamini–Hochberg correction. Symmetric overlap in PC1–PC2 space was calculated from two-dimensional kernel densities (MASS; Venables & Ripley, 2002), and asymmetric containment as the percentage of one group’s structures lying within the 95% highest-density region of the other (**SI Appendix Table S4**).

### Sequence-based HMM profile comparisons

The analysis utilized the HH-suite3 software package for sensitive remote homology detection, using the non-redundant FAD-binding structures as the search query (Remmert et al., 2012; Steinegger et al., 2019). First, multiple sequence alignments (MSAs) were generated of each query using HHblits against the UniRef30 database (version UniRef30_2020_06; Suzek et al., 2007; The UniProt Consortium et al., 2025) with one iteration. The generated MSAs were then queried against the SCOP95 structure database (version scop95_01Mar17) using the HHsearch program, which output aligned sequences with alignment scores, probability values, and E-values for potential structural templates. Both programs were run using default parameters, local alignment mode, and MAC realignment of 0.35. Hits were assigned to their respective domain superfamily by their SCOPe classification (fold c.2, NAD(P)-binding Rossmann fold domains; fold c.3, FAD/NAD(P)-binding domains).

### Cofactor conformation analysis

This analysis used the database of full-length structures, including the non-canonical FAD-binding Rossmann fold group. A Python script iterated over all PDB files in the designated structure folder and analyzed cofactor positions (published on GitHub (Magnus, 2026)). Within structures with bound cofactors (Chemical component IDs: NAD, NAI, NAJ, NAX (for NAD), FAD, FAS, FDA (for FAD) and NAP, NDP, and NPD (for NADP)), the atomic coordinates for the three atoms used for the cofactor conformation angle measurements were identified: For FAD atoms N9A, PA and N10 were used; for NAD and NADP atoms N9A, PA and N1N were used (Final count: n_FAD_ = 469, n_NAD_ = 441, n_NADP_ = 347, n_NAD (NC FAD-RF)_ = 19, n_NADP (NC FAD-RF)_ = 50). The angles formed by these three atoms (N9A - PA -N10; N9A -PA -N1N) were calculated using the vector dot product formula. Outliers were checked manually and removed if the cofactor did not bind close to the phosphate-binding loop of the Rossmann fold domain. Resulting data were visualized as a boxplot to compare the distributions across the different cofactor populations. Pairwise differences between the five groups were tested in R with Welch’s t-test, with Holm correction for the ten comparisons. Effect sizes were quantified as Cohen’s d (pooled standard deviation), with 95% confidence intervals based on a normal approximation of its standard error (**SI Appendix Tables S5 and S6**).

### Cofactor-contacting residues

The databases of extracted domains without domain insertions were used for the analysis. Structures were split into first and second halves following the same protocol as described above. Only half domains in which the phosphorus atoms of the associated cofactor lay within 6.0 Å of the glycine-rich strand and the following eight residues were considered for the analysis. Accepted chemical component IDs were FAD, FAS, and FDA for the FAD-binding fold (n_FAD_= 405), and NAD, NAI, NAJ, and NAX (NAD) and NAP, NDP, and NPD (NADP) for the NAD(P)-binding fold (n_NAD_= 437 and n_NADP_= 346). The assigned cofactor was written into both half files. A residue was considered as interacting if any of its heavy atoms (backbone or side chain) was present within 4.0 Å of a cofactor heavy atom. Only residues present within the two halves are counted, excluding any residue in the β3-β4 connection. The interacting residue was then assigned to the moiety of the nearest cofactor atom (adenine, adenine ribose, pyrophosphate, ribose/ribitol, nicotinamide/flavin). For each protein and moiety, the percentage of contacts in the first half was calculated as first / (first + second) x 100. Moieties without contacts in either half were omitted. Distributions per fold group were plotted as boxplots in R. Deviation from an equal contribution of both halves (50%) was tested for each group and moiety with a two-sided one-sample Wilcoxon signed-rank test, with Benjamini–Hochberg correction across all tests **(SI Appendix Table S7**).

### Structural alignment within superfamilies

Structural alignment was performed using the database of extracted domains excluding domain insertions for the FAD- and NAD(P)-binding Rossmann fold. Non-canonical FAD-binding Rossmann fold domains were excluded from the canonical FAD-binding alignment, and instead aligned as a separate group. PyMOL’s cealign algorithm was chosen for structural alignment due to low sequence similarity between structures (Schrödinger, LLC., (n.d.)). Each group was aligned onto a reference domain (NAD(P): 3qsg; FAD: 7br0; non-canonical FAD: 7bq6) (Script for the structural alignment can be found on GitHub (Magnus, 2026)). Residue correspondences were then refined by iterated mutual-nearest-neighbor matching of Cα atoms (final cutoff 4.0 Å). References were chosen from candidates scored by the number of well-occupied columns and confirmed manually with a preference for smaller structures to limit insertions in the columns set. To account for biases due to choice of reference, the structural alignment and the insertion analysis was rerun using three other high-scoring structures as references (<10% poorly aligned structures, alignment quality > 0.5, **SI Appendix Table S9 and S10**). A column is referred to as scaffold if ≥50% of domains occupied it and ≥70% of those agreed on the secondary-structure state. Scaffold columns were assigned to the main Rossmann fold secondary structure elements through manual annotation against the reference structure. The alignment was used to inform both the sequence logos and the insertion analysis.

### Sequence logo generation

Due to low sequence similarity across the superfamilies, sequence logos were generated from the structural alignment using sequences from columns corresponding to the secondary structure elements of interest (Script available on GitHub (Magnus, 2026)). For each secondary structure, the length of the strand or helix was counted within the reference structure; three additional residues were added to each side of the extracted sequence and numbered by distance from the element boundary. The column with the highest occupancy within each secondary structure was used as an anchor to identify the equivalent structural position in each aligned domain. If the anchor column was not present within a specific domain, the nearest column with the highest occupancy was used instead. From the anchor, the amino acid sequence spanning the previously calculated length (span of reference secondary structure + 3 residues before and after) was identified and extracted to a FASTA file. As the resulting FASTA sequences had consistent lengths, the sequence logos could be generated from this file using WebLogo (Crooks et al., 2004) without further sequence alignment (Sequence logos were generated using default parameters from WebLogo and the chemistry color scheme). Anchor columns were used instead of direct comparison of the aligned columns, to account for small misalignments and to avoid skipping unmapped residues. If the secondary structure could not be identified due to a lack of corresponding columns, they were disregarded. The following elements were analyzed: FAD: β4 (n= 499), β5 (n= 450), α3 (n= 318), α4 (n= 425); and NAD(P): β4 (n= 1790), β5 (n= 1815), β6 (n= 1762), α3 (n= 1481), α4 (n= 1243).

### Insertion analysis

Insertions were identified based on the previously generated structural alignment of each group (NAD(P)-binding, canonical FAD-binding and non-canonical FAD-binding Rossmann folds; reference structures 3qsg, 7br0 and 7bq6, respectively). Anchor residues were defined as residues aligned to scaffold columns (occupancy of at least 50% and a consensus secondary structure of at least 70%), that lie within the core secondary structure elements of the Rossmann fold (β1-β5/6, α1-α4, and the connection strands or helix), and whose consensus secondary structure matches the element type. Anchors were restricted to the secondary structure elements as scaffold columns within the variable loops depended strongly on the reference structure for the alignment. In the non-canonical FAD-binding fold α3 was not structurally conserved and often absent, and therefore not used as an anchor; the region preceding β5′ was analyzed as a single N-terminal region. For each domain, the length of the inter-element regions was calculated from the residue numbers from the last anchor of one element to the first anchor of the next, allowing unresolved residues to be counted. Residues from excised domains, while not part of the structural alignment, were counted toward the length of the region from which they were excised. Terminal regions were calculated from the domain’s first residue to the first anchor (N-ter) and from the last anchor to the domain’s last residue (C-ter). If a domain lacked anchors for an element, the region spanning this element was treated as a separate region. As the position of α3 was variable between FAD-binding domains and lacked an anchor in a significant number of domains, the whole stretch between β4 and β5 was additionally compared with its modal length. For each inter-element and terminal region per alignment, the modal length was defined as the most common length among domains with a length at or below the median for that region, which prevents frequent insertions from defining the baseline. The insertion length of a domain was then calculated as its region length minus the modal length for that region, and regions with an insertion length of more than 5 residues were counted as insertions in the analysis. Modal lengths were consistent between alignments with different reference structures (**SI Appendix Table S9 and S10**). For each region we report the percentage of domains with an insertion, the median insertion length, and the interquartile range based on the main reference structures (SI Appendix Table S8). We also report the median insertion length and the percent of domains for the nine additional structural alignments (three per group) performed with other reference structures to assess the robustness of the method (**SI Appendix Table S10).** For the position analysis, each insertion was placed at the last anchor before it, that is, at the end of the preceding secondary structure element. The x-axis spans the length of the reference structure, excluding residues from inserted domains (**SI Appendix Fig. S10**). For the length analysis, insertion lengths were binned in 5-residue bins and shown per 100 domains and colored by position in the fold (N-terminal, first half, second half, C-terminal) (**SI Appendix Fig. S11**). For clarity, the secondary structure elements of non-canonical Rossmann fold domains were named according to the canonical convention (strand order 3-2-1-4-5) rather than by the sequence order specific to the permuted non-canonical fold (strand order 4-3-2-5-1). All scripts for insertion assignment and R analyses are available on GitHub (Magnus, 2026).

### Structural clustering and visualization

To visualize insertion patterns, we used the domain database including domain insertions. Non-canonical FAD-binding domains were therefore run as insertions, not separate domain structures. Domains were compared by an all-vs-all TM-align algorithm within each superfamily following the same protocol as described for the half domain analysis. A stricter threshold of TM-scores of > 0.8 was used to build the network, yielding smaller, more structurally homogeneous clusters. One representative structure was selected for each cluster with more than 5 associated structures (**SI Appendix Fig. S13**) (N_FAD_ clusters = 18, N_NAD(P)_ clusters = 50). Representative domains, including internal domain insertions, were superimposed in PyMOL using cealign. Residues present within insertions were colored by the category assigned by the insertion analysis (For insertion: N-terminal as green, internal first half as orange, internal second half as red and C-terminal insertions as purple) and all the remaining residues were colored gray. Representative structures are shown as ribbons with 0.5 transparency. The reference structures used for the structural alignment are shown as an opaque cartoon (FAD= 7br0, NAD(P)= 3qsg).

## Data availability

All Python and R scripts for data analysis can be found in the github repository https://github.com/lilianmagnus98-lgtm/RossmannFold_Symmetry. Supplementary figures and tables with statistical analysis can be found in the SI Appendix. Tables of raw data are publicly available on Zenodo (DOI: 10.5281/zenodo.25174210).

## Acknowledgments

P.L. gratefully acknowledges funding from the Okinawa Institute of Science and Technology (OIST). Y.A.M. has been supported by Japan Society for the Promotion of Science (JSPS) KAKENHI 24K17829. The authors want to thank Margaux Aubel for giving constructive feedback. Nir Ben Tal commented on an earlier version of this manuscript.

## Author contributions

P.L. and L.M. conceived the project and designed the experiments. Y.A.M. conceptualized the symmetry/evolvability framework. L.M. performed all the experiments. P.L., L.M. and Y.A.M. analyzed the data. P.L., L.M., Y.A.M. and S.T.P. discussed the results. P.L. supervised the project. P.L., Y.A.M. and L.M. wrote the manuscript, with comments from S.T.P.

L.M. and Y.A.M. contributed equally.

## Declaration of generative AI and AI-assisted technologies

In preparation of this manuscript, the authors used Claude (Anthropic) and Gemini (Google) to assist with writing Python and R scripts for data analysis and plotting. Claude and Gemini have also been used to identify grammatical mistakes within the manuscript and suggest alternative phrasing and corrections. All suggestions were reviewed and incorporated manually. The authors take full responsibility for the content of the publication.

## Notes

https://github.com/lilianmagnus98-lgtm/RossmannFold_Symmetry

https://doi.org/10.5281/zenodo.25174210

### Competing Interest Statement

The authors have declared no competing interest.

## References

Aravind, L., Mazumder, R., Vasudevan, S., & Koonin, E. V. (2002). Trends in protein evolution inferred from sequence and structure analysis. Current Opinion in Structural Biology, 12(3), 392–399. 10.1016/S0959-440X(02)00334-2

Atkin, K. E., Reiss, R., Koehler, V., Bailey, K. R., Hart, S., Turkenburg, J. P., Turner, N. J., Brzozowski, A. M., & Grogan, G. (2008). The Structure of Monoamine Oxidase from Aspergillus niger Provides a Molecular Context for Improvements in Activity Obtained by Directed Evolution. Journal of Molecular Biology, 384(5), 1218–1231. 10.1016/j.jmb.2008.09.090

Berman, H. M., Westbrook, J., Feng, Z., Gilliland, G., Bhat, T. N., Weissig, H., Shindyalov, I. N., & Bourne, P. E. (2000). The Protein Data Bank. Nucleic Acids Research, 28(1), 235–242. 10.1093/nar/28.1.235

Blaber, M., Lee, J., & Longo, L. (2012). Emergence of symmetric protein architecture from a simple peptide motif: Evolutionary models. Cellular and Molecular Life Sciences, 69(23), 3999– 4006. 10.1007/s00018-012-1077-3

Blaza, J. N., Bridges, H. R., Aragão, D., Dunn, E. A., Heikal, A., Cook, G. M., Nakatani, Y., & Hirst, J. (2017). The mechanism of catalysis by type-II NADH:quinone oxidoreductases. Scientific Reports, 7(1), 40165. 10.1038/srep40165

Blundell, T. L., & Srinivasan, N. (1996). Symmetry, stability, and dynamics of multidomain and multicomponent protein systems. Proceedings of the National Academy of Sciences, 93(25), 14243–14248. 10.1073/pnas.93.25.14243

Buda, K., Miton, C. M., Fan, X. C., & Tokuriki, N. (2023). Molecular determinants of protein evolvability. Trends in Biochemical Sciences, 48(9), 751–760. 10.1016/j.tibs.2023.05.009

Carugo, O., & Argos, P. (1997). NADP-Dependent enzymes. II: Evolution of the mono- and dinucleotide binding domains. *Proteins: Structure*, Function, and Genetics, 28(1), 29–40. 10.1002/(SICI)1097-0134(199705)28:1%3C29::AID-PROT3%3E3.0.CO;2-E

Cheng, H., Schaeffer, R. D., Liao, Y., Kinch, L. N., Pei, J., Shi, S., Kim, B.-H., & Grishin, N. V. (2014). ECOD: An Evolutionary Classification of Protein Domains. PLoS Computational Biology, 10(12), e1003926. 10.1371/journal.pcbi.1003926

Crooks, G. E., Hon, G., Chandonia, J.-M., & Brenner, S. E. (2004). WebLogo: A sequence logo generator. Genome Research, 14(6), 1188–1190. 10.1101/gr.849004

Dalhus, B., Saarinen, M., Sauer, U. H., Eklund, P., Johansson, K., Karlsson, A., Ramaswamy, S., Bjørk, A., Synstad, B., Naterstad, K., Sirevåg, R., & Eklund, H. (2002). Structural Basis for Thermophilic Protein Stability: Structures of Thermophilic and Mesophilic Malate Dehydrogenases. Journal of Molecular Biology, *318*(3), 707–721. 10.1016/S0022-2836(02)00050-5

Dawson, N., Sillitoe, I., Marsden, R. L., & Orengo, C. A. (2017). The Classification of Protein Domains. In J. M. Keith (Ed.), Bioinformatics (Vol. 1525, pp. 137–164). Springer New York. 10.1007/978-1-4939-6622-6_7

De Araújo, N. C., Bury, P. D. S., Tavares, M. T., Huang, F., Parise-Filho, R., Leadlay, P., & Dias, M. V. B. (2019). Crystal Structure of GenD2, an NAD-Dependent Oxidoreductase Involved in the Biosynthesis of Gentamicin. ACS Chemical Biology, 14(5), 925–933. 10.1021/acschembio.9b00115

Dellus-Gur, E., Toth-Petroczy, A., Elias, M., & Tawfik, D. S. (2013). What makes a protein fold amenable to functional innovation? Fold polarity and stability trade-offs. Journal of Molecular Biology, 425(14), 2609–2621. 10.1016/j.jmb.2013.03.033

Dohmen, E., Klasberg, S., Bornberg-Bauer, E., Perrey, S., & Kemena, C. (2020). The modular nature of protein evolution: Domain rearrangement rates across eukaryotic life. BMC Evolutionary Biology, 20(1), 30. 10.1186/s12862-020-1591-0

Duarte, J. M., Dutta, S., Goodsell, D. S., & Burley, S. K. (2022). Exploring protein symmetry at the RCSB Protein Data Bank. Emerging Topics in Life Sciences, 6(3), 231–243. 10.1042/ETLS20210267

Dym, O., & Eisenberg, D. (2001). Sequence-structure analysis of FAD-containing proteins. Protein Science, 10(9), 1712–1728. 10.1110/ps.12801

Fata, F., Gencheva, R., Cheng, Q., Lullo, R., Ardini, M., Silvestri, I., Gabriele, F., Ippoliti, R., Bulman, C. A., Sakanari, J. A., Williams, D. L., Arnér, E. S. J., & Angelucci, F. (2022). Biochemical and structural characterizations of thioredoxin reductase selenoproteins of the parasitic filarial nematodes Brugia malayi and Onchocerca volvulus. Redox Biology, 51, 102278. 10.1016/j.redox.2022.102278

Fortenberry, C., Bowman, E. A., Proffitt, W., Dorr, B., Combs, S., Harp, J., Mizoue, L., & Meiler, J. (2011). Exploring symmetry as an avenue to the computational design of large protein domains. Journal of the American Chemical Society, 133(45), 18026–18029. 10.1021/ja2051217

Fu, L., Niu, B., Zhu, Z., Wu, S., & Li, W. (2012). CD-HIT: Accelerated for clustering the next- generation sequencing data. Bioinformatics, 28(23), 3150–3152. 10.1093/bioinformatics/bts565

Hanukoglu, I. (2017). Conservation of the Enzyme–Coenzyme Interfaces in FAD and NADP Binding Adrenodoxin Reductase—A Ubiquitous Enzyme. Journal of Molecular Evolution, 85(5– 6), 205–218. 10.1007/s00239-017-9821-9

Hekkelman, M. L., Salmoral, D. Á., Perrakis, A., & Joosten, R. P. (2025). DSSP 4: FAIR annotation of protein secondary structure. Protein Science, 34(8), e70208. 10.1002/pro.70208

Hicks, K. A., Yuen, M. E., Zhen, W. F., Gerwig, T. J., Story, R. W., Kopp, M. C., & Snider, M. J. (2016). Structural and Biochemical Characterization of 6-Hydroxynicotinic Acid 3-Monooxygenase, A Novel Decarboxylative Hydroxylase Involved in Aerobic Nicotinate Degradation. Biochemistry, 55(24), 3432–3446. 10.1021/acs.biochem.6b00105

Hu, J., Komakula, A., & Fraser, M. E. (2017). Binding of hydroxycitrate to human ATP-citrate lyase. Acta Crystallographica Section D Structural Biology, 73(8), 660–671. 10.1107/S2059798317009871

Johnston, I. G., Dingle, K., Greenbury, S. F., Camargo, C. Q., Doye, J. P. K., Ahnert, S. E., & Louis, A. A. (2022). Symmetry and simplicity spontaneously emerge from the algorithmic nature of evolution. Proceedings of the National Academy of Sciences, 119(11), e2113883119. 10.1073/pnas.2113883119

Kabsch, W., & Sander, C. (1983). Dictionary of protein secondary structure: Pattern recognition of hydrogen-bonded and geometrical features. Biopolymers, 22(12), 2577–2637. 10.1002/bip.360221211

Kashihara, A., Yokoyama, S., Kuramitsu, S., & RIKEN Structural Genomics/Proteomics Initiative (RSGI). (2005). *Crystal Structure of thioredoxin reductase-related protein TTHA0370 from Thermus thermophilus HB8: 2cvj* [Data set]. 10.2210/pdb2cvj/pdb

Kim, C., Basner, J., & Lee, B. (2010). Detecting internally symmetric protein structures. BMC Bioinformatics, 11(1), 303. 10.1186/1471-2105-11-303

Kleiger, G., & Eisenberg, D. (2002). GXXXG and GXXXA Motifs Stabilize FAD and NAD(P)-binding Rossmann Folds Through Cα–H⋯O Hydrogen Bonds and van der Waals Interactions. Journal of Molecular Biology, 323(1), 69–76. 10.1016/S0022-2836(02)00885-9

Koide, S. (2009). Generation of new protein functions by nonhomologous combinations and rearrangements of domains and modules. Current Opinion in Biotechnology, 20(4), 398–404. 10.1016/j.copbio.2009.07.007

Li, W., & Godzik, A. (2006). Cd-hit: A fast program for clustering and comparing large sets of protein or nucleotide sequences. Bioinformatics, 22(13), 1658–1659. 10.1093/bioinformatics/btl158

Lupas, A. N., Ponting, C. P., & Russell, R. B. (2001). On the Evolution of Protein Folds: Are Similar Motifs in Different Protein Folds the Result of Convergence, Insertion, or Relics of an Ancient Peptide World? Journal of Structural Biology, 134(2–3), 191–203. 10.1006/jsbi.2001.4393

Magnus, L. (2026). *RossmannFold Symmetry* [Computer software]. GitHub. https://github.com/lilianmagnus98-lgtm/RossmannFold_Symmetry

Masel, J., & Trotter, M. V. (2010). Robustness and evolvability. Trends in Genetics, 26(9), 406– 414. 10.1016/j.tig.2010.06.002

Medvedev, K. E., Kinch, L. N., Dustin Schaeffer, R., Pei, J., & Grishin, N. V. (2021). A fifth of the protein world: Rossmann-like proteins as an evolutionarily successful structural unit. Journal of Molecular Biology, 433(4), 166788. 10.1016/j.jmb.2020.166788

Medvedev, K. E., Kinch, L. N., Schaeffer, R. D., & Grishin, N. V. (2019). Functional analysis of Rossmann-like domains reveals convergent evolution of topology and reaction pathways. PLOS Computational Biology, 15(12), e1007569. 10.1371/journal.pcbi.1007569

Michalska, K., Wu, R., Bearden, J., Joachimiak, A., & Midwest Center for Structural Genomics (MCSG). (2011). *Crystal structure of NAD-binding phosphogluconate dehydrogenase-like protein from Alicyclobacillus acidocaldarius: 3qsg* [Data set]. 10.2210/pdb3qsg/pdb

Nowotny, P., Hermann, J., Li, J., Krautenbacher, A., Klöpfer, K., Hekmat, D., & Weuster-Botz, D. (2019). Rational Crystal Contact Engineering of Lactobacillus brevis Alcohol Dehydrogenase To Promote Technical Protein Crystallization. Crystal Growth & Design, *19*(4), 2380–2387. 10.1021/acs.cgd.9b00067

Osadchy, M., & Kolodny, R. (2011). Maps of protein structure space reveal a fundamental relationship between protein structure and function. Proceedings of the National Academy of Sciences, 108(30), 12301–12306. 10.1073/pnas.1102727108

Poncet-Montange, G., Ducasse-Cabanot, S., Quemard, A., Labesse, G., & Cohen-Gonsaud, M. (2007). Lack of dynamics in the MabA active site kills the enzyme activity: Practical consequences for drug-design studies. Acta Crystallographica Section D Biological Crystallography, 63(8), 923–925. 10.1107/S0907444907024158

R Core Team. (2026). *R: A Language and Environment for Statistical Computing* [Computer software]. R Foundation for Statistical Computing. https://www.R-project.org/

Raanan, H., Poudel, S., Pike, D. H., Nanda, V., & Falkowski, P. G. (2020). Small protein folds at the root of an ancient metabolic network. Proceedings of the National Academy of Sciences, 117(13), 7193–7199. 10.1073/pnas.1914982117

Remmert, M., Biegert, A., Hauser, A., & Söding, J. (2012). HHblits: Lightning-fast iterative protein sequence searching by HMM-HMM alignment. Nature Methods, 9(2), 173–175. 10.1038/nmeth.1818

Rossmann, M. G., Moras, D., & Olsen, K. W. (1974). Chemical and biological evolution of a nucleotide-binding protein. Nature, 250(5463), 194–199. 10.1038/250194a0

Schrödinger, LLC. (n.d.). *The PyMOL Molecular Graphics System, Version 3.0* [Computer software].

Seya, K., Corlett, T., Giaffar, H., Buttelli, A. L., Lemay-St-Denis, C., Fujishima, K., Kamerlin, S. C. L., Kolodny, R., Smith, E., & Longo, L. (2026). Nucleotide-binding motifs nucleated folding of the first enzymes. bioRxiv. 10.64898/2026.08.08.743454

Shannon, P., Markiel, A., Ozier, O., Baliga, N. S., Wang, J. T., Ramage, D., Amin, N., Schwikowski, B., & Ideker, T. (2003). Cytoscape: A Software Environment for Integrated Models of Biomolecular Interaction Networks. Genome Research, 13(11), 2498–2504. 10.1101/gr.1239303

Söding, J., & Lupas, A. N. (2003). More than the sum of their parts: On the evolution of proteins from peptides. BioEssays, 25(9), 837–846. 10.1002/bies.10321

Steinegger, M., Meier, M., Mirdita, M., Vöhringer, H., Haunsberger, S. J., & Söding, J. (2019). HH-suite3 for fast remote homology detection and deep protein annotation. BMC Bioinformatics, 20(1), 473. 10.1186/s12859-019-3019-7

Suzek, B. E., Huang, H., McGarvey, P., Mazumder, R., & Wu, C. H. (2007). UniRef: Comprehensive and non-redundant UniProt reference clusters. Bioinformatics, 23(10), 1282–1288. 10.1093/bioinformatics/btm098

The UniProt Consortium, Bateman, A., Martin, M.-J., Orchard, S., Magrane, M., Adesina, A., Ahmad, S., Bowler-Barnett, E. H., Bye-A-Jee, H., Carpentier, D., Denny, P., Fan, J., Garmiri, P., Gonzales, L. J. D. C., Hussein, A., Ignatchenko, A., Insana, G., Ishtiaq, R., Joshi, V., … Zhang, J. (2025). UniProt: The Universal Protein Knowledgebase in 2025. Nucleic Acids Research, 53(D1), D609–D617. 10.1093/nar/gkae1010

Tokuriki, N., & Tawfik, D. S. (2009). Protein Dynamism and Evolvability. Science, 324(5924), 203–207. 10.1126/science.1169375

Toledo-Patiño, S., Pascarelli, S., Uechi, G., & Laurino, P. (2022). Insertions and deletions mediated functional divergence of Rossmann fold enzymes. Proceedings of the National Academy of Sciences, 119(48), e2207965119. 10.1073/pnas.2207965119

Tóth-Petróczy, Á., & Tawfik, D. S. (2014). The robustness and innovability of protein folds. Current Opinion in Structural Biology, 26, 131–138. 10.1016/j.sbi.2014.06.007

Touw, W. G., Baakman, C., Black, J., te Beek, T. A. H., Krieger, E., Joosten, R. P., & Vriend, G. (2015). A series of PDB-related databanks for everyday needs. Nucleic Acids Research, *43*(D1), D364– D368. 10.1093/nar/gku1028

Tsunematsu, Y., Maeda, N., Sato, M., Hara, K., Hashimoto, H., Watanabe, K., & Hertweck, C. (2021). Specialized Flavoprotein Promotes Sulfur Migration and Spiroaminal Formation in Aspirochlorine Biosynthesis. Journal of the American Chemical Society, 143(1), 206–213. 10.1021/jacs.0c08879

Venables, W. N., & Ripley, B. D. (2002). Modern Applied Statistics with S. Fourth Edition. Springer.

Wierenga, R. K., De Maeyer, M. C. H., & Hol, W. G. J. (1985). Interaction of pyrophosphate moieties with α-helixes in dinucleotide-binding proteins. Biochemistry, *24*(6), 1346–1357. 10.1021/bi00327a012

Yadid, I., & Tawfik, D. S. (2007). Reconstruction of functional β-propeller lectins via homo-oligomeric assembly of shorter fragments. Journal of Molecular Biology, 365(1), 10–17. 10.1016/j.jmb.2006.09.055

Zhang, Y. (2005). TM-align: A protein structure alignment algorithm based on the TM-score. Nucleic Acids Research, 33(7), 2302–2309. 10.1093/nar/gki524

