## Supplementary material for "Symmetry and evolvability: Insertion tolerance in the Rossmann fold evolution": SI Appendix

Email: paola.laurino@oist.jp


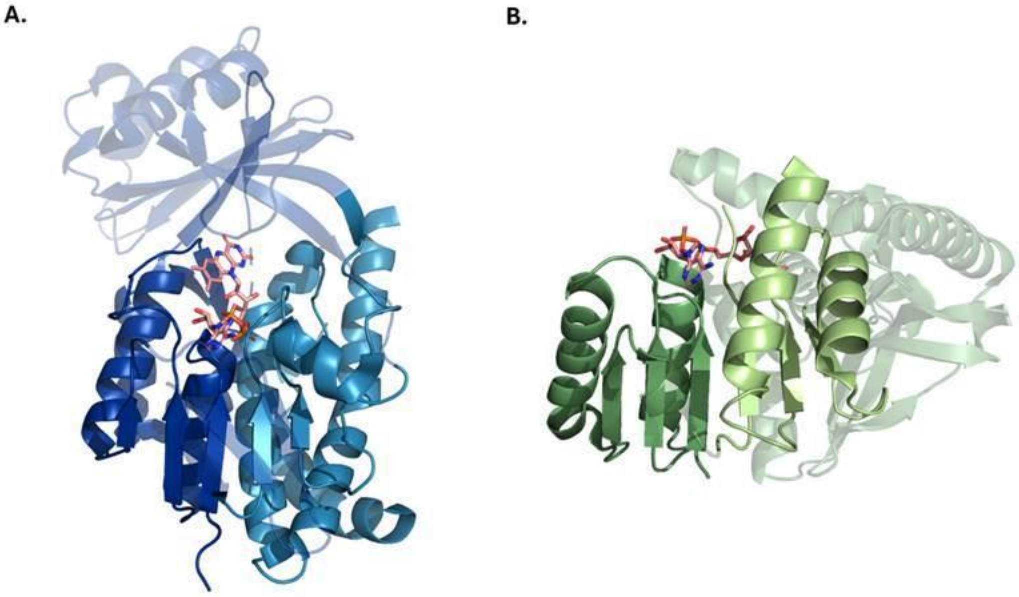


**Supplementary Figure 1: Representative structures of first and second halves of the Rossmann fold. A.** Representative structure of the first and second halves of FAD-binding proteins. The first half (shown in dark blue) is the region from the start of the Rossmann fold to the two amino acids after the β-strand before the connecting β-sheet. The second half (light blue) is the region two amino acids before the next β-strand after the connecting β-sheet until the end of the Rossmann fold. Any region outside of the first and second halves (including any non-Rossmann N-terminal and C-terminal regions, other inserted domains, and the connecting β-sheet) are shown as transparent. PDB ID: 2E5V (Sakuraba et al., 2008). **B.** Representative structure of the first and second halves of NAD(P)-binding proteins. The first half (shown in dark green) is the region from the start of the Rossmann fold to the two amino acids after the β-strand before the connecting α-helix. The second half (light green) is the region two amino acids before the next β-strand after the connecting α-helix until the end of the Rossmann fold. Any region outside of the first and second halves (including any non-Rossmann N-terminal and C-terminal regions, other inserted domains, and the connecting α-helix) are shown as transparent. PDB ID: 1GV0 (Dalhus et al., 2002). Both cofactors are shown in pink.

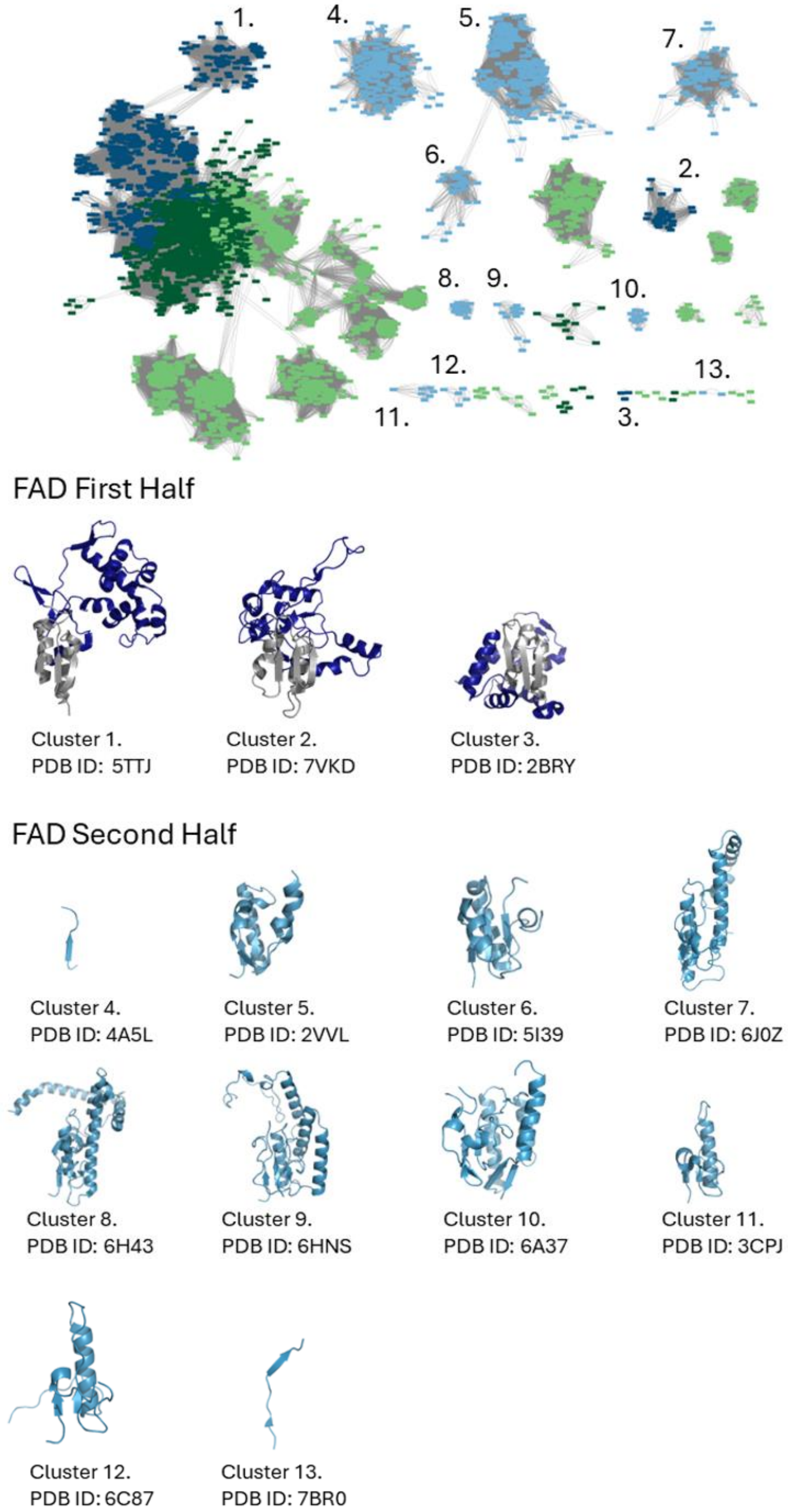



**Supplementary Figure 2: Structural representatives for each of the non-main FAD First and FAD Second Half clusters.** Network shown with numbered clusters at the top; FAD First Half clusters (dark blue, 1 – 3) and FAD Second Half clusters (light blue, 4 – 13). For each cluster, one representative half structure is shown. For FAD First Half structures, the minimal fold is colored in gray, and anything outside of this segment is highlighted using dark blue. As the FAD Second Half does not contain the minimal fold, the entire structure is colored light blue. The PDB codes of each structure are listed underneath the structure, all references for the structures can be found in the **SI Appendix table S11**.

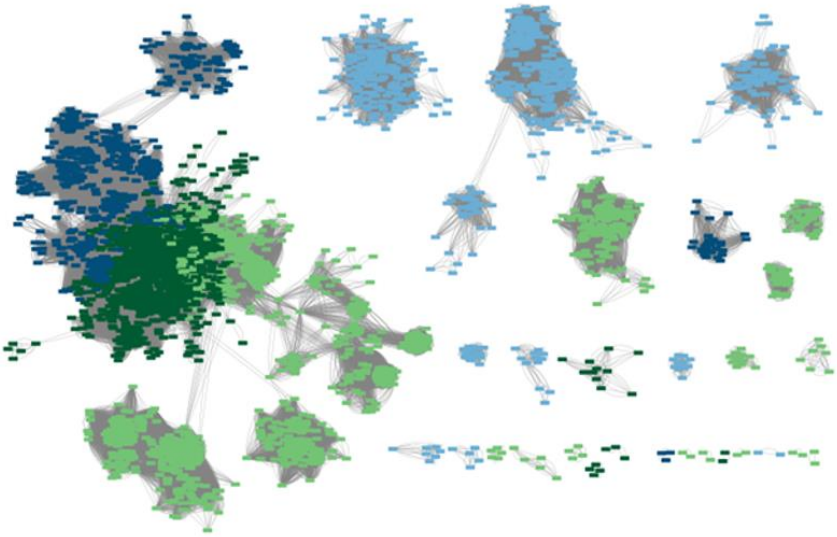

#### NAD(P) First Half

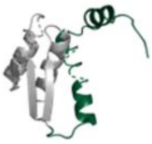

Cluster 1.
PDB ID: 3K5W

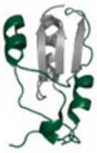

Cluster 2.
PDB ID: 6ND0

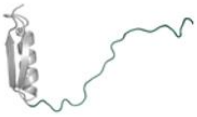

Cluster 3.
PDB ID: 2FR0

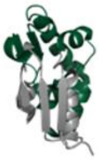

Cluster 4.
PDB ID: 6YK9

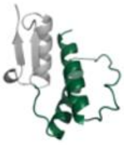

Cluster 5.
PDB ID: 2Q99

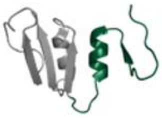

Cluster 6.
PDB ID: 5C4R

#### NAD(P) Second Half

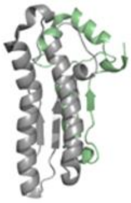

Cluster 7.
PDB ID: 5GWR

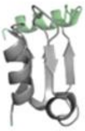

Cluster 8.
PDB ID: 3GFB

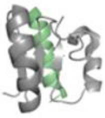

Cluster 9.
PDB ID: 2HJS

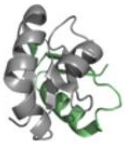

Cluster 10.
PDB ID: 3TRI

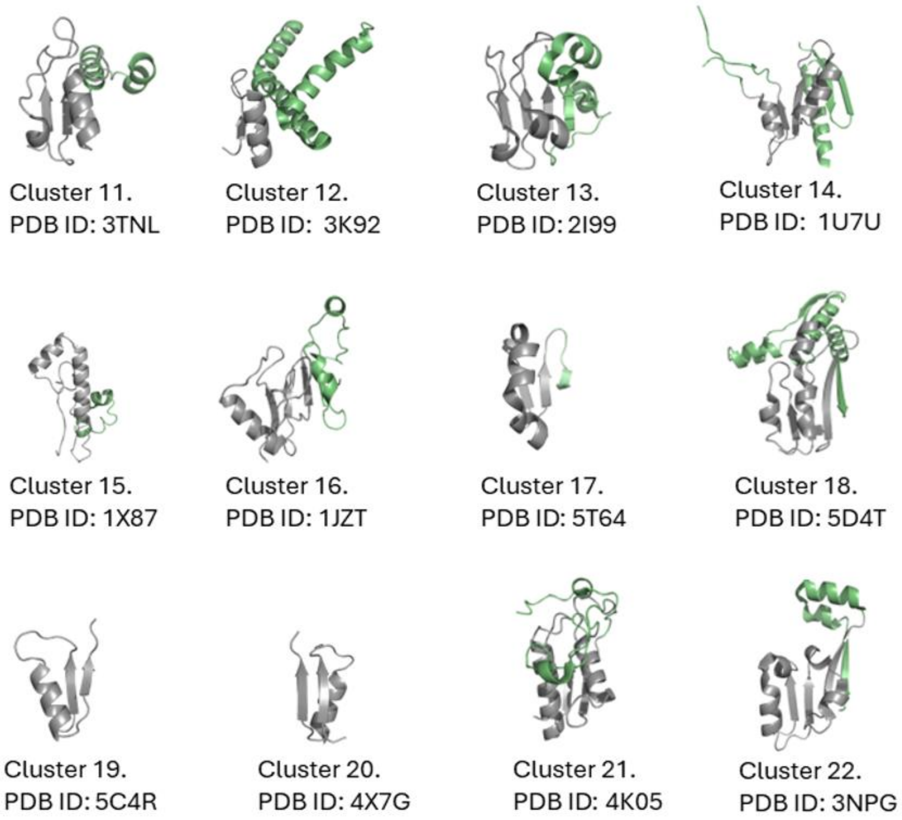


**Supplementary Figure 3: Structural representatives for each of the non-main NAD(P) First Half and NAD(P) Second Half clusters.** Network with numbered clusters at the top; NAD(P) First Half clusters (dark green, 1 – 6) and NAD(P) Second Half clusters (light green, 7 – 22). For each cluster, one representative half structure is shown. The minimal fold is colored in gray, and anything outside of this segment is highlighted using dark or light green for NAD(P) First or Second Halves respectively. The PDB code of each representative structure is listed underneath the structure, all references for the structures can be found in the **SI Appendix table S11**.

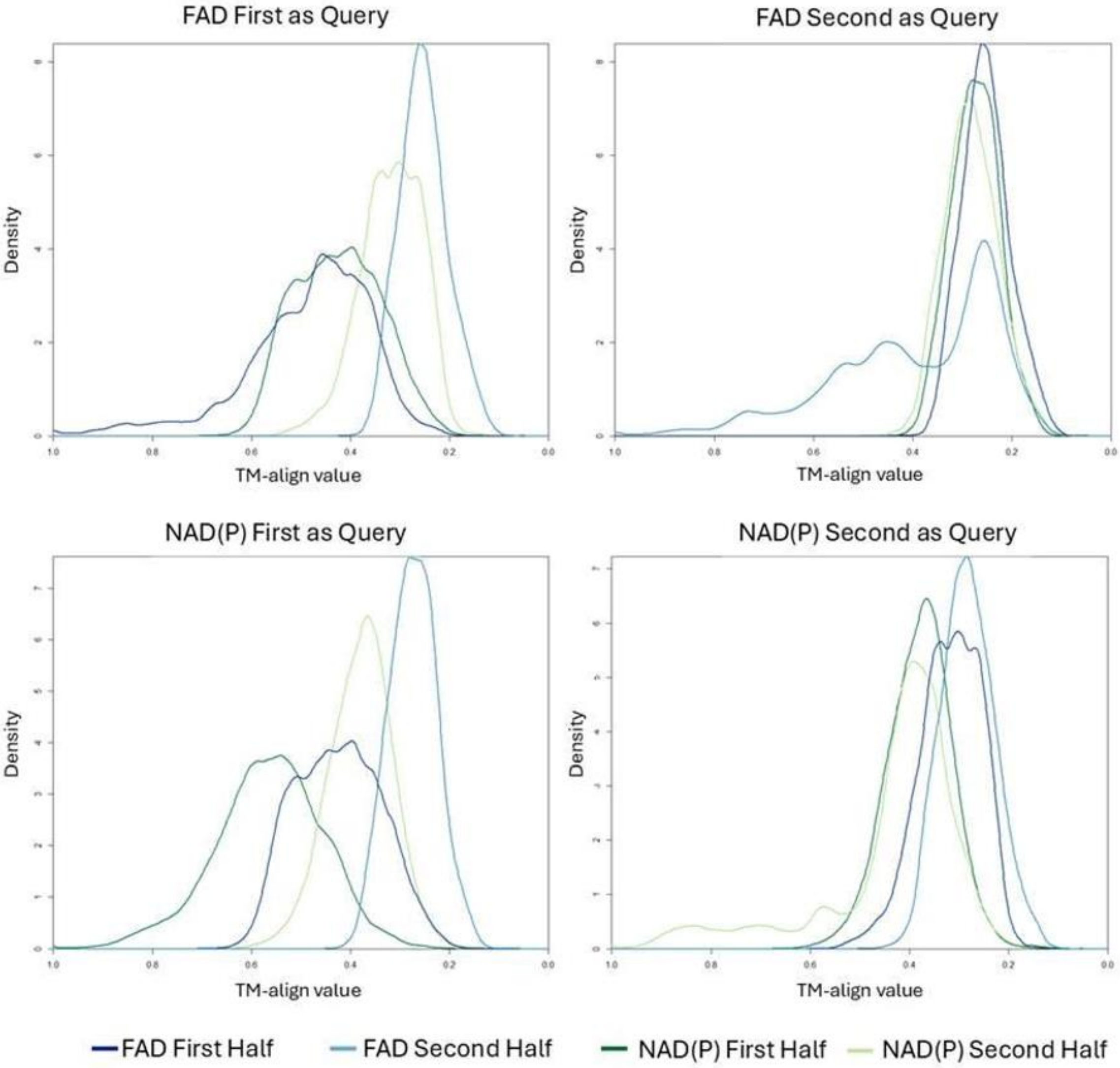


**Supplementary Figure 4: Distribution of TM-align values of one of the four subdomain groups to all other groups.** From the full dataset TM-align values for interactions between one group to all other groups are separated, then distributions of TM-align values for that group to all other groups are visualized (Dark green= NAD(P) First Half, Light green = NAD(P) Second Half, Dark blue = FAD First Half, Light blue = FAD Second Half). FAD Second Half scores are shifted toward lower values than the other subgroups.

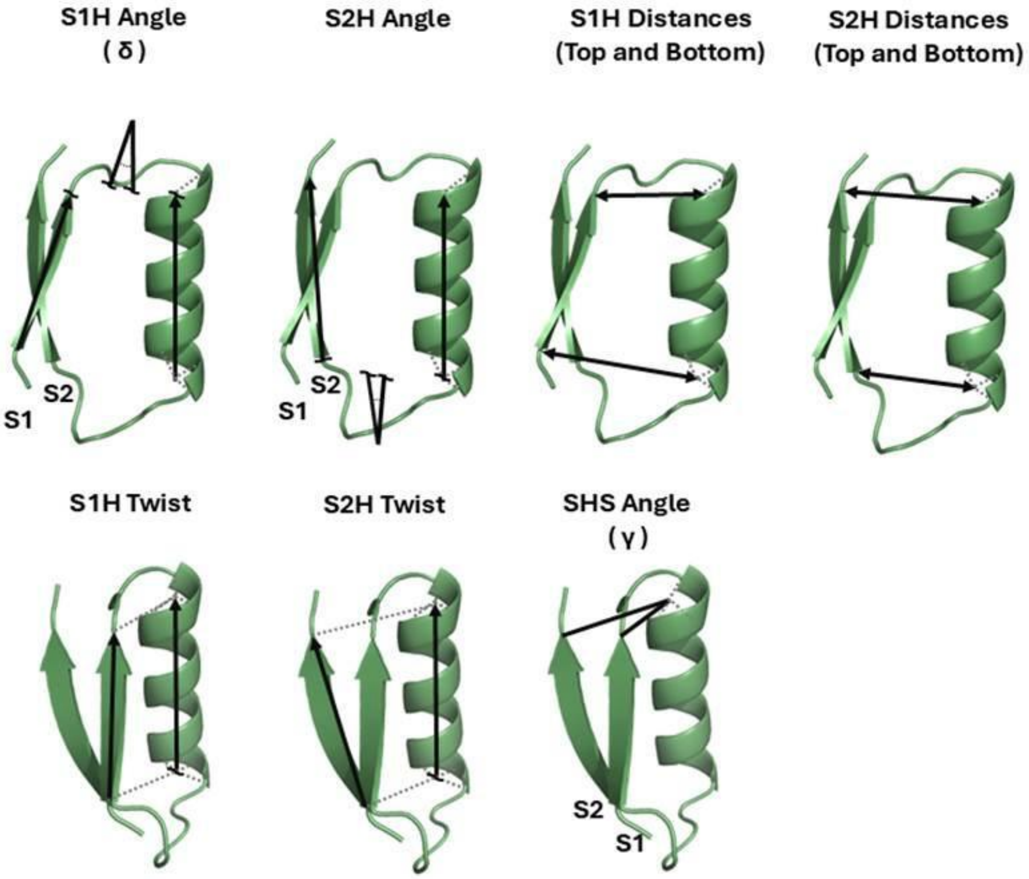


**Supplementary Figure 5: Schematic representation of the geometric features used in the analysis.** Strand-Helix angles (S1H/S2H Angles): The acute angle between the strand 1 vector (S1H) and the helix vector, or strand 2 vector (S2H) and the helix vector. Strand vectors are calculated from the N-terminal centroid (the center between the $C\alpha$ of the two N-ter residues) to the C-terminal centroid (the center between the $C\alpha$ of the two C-ter residues) of the strand. The Helix vector is calculated from the C-terminal centroid (the center between the $C\alpha$ of the three C-ter residues) to the N-terminal centroid (the center between the $C\alpha$ of three N-ter residues). Endpoint distances (S1H/S2H top/bottom distances) are calculated as the distance between the position of the Strand C-terminus centroid and the Helix N-terminal centroid (“top”) or the distance between the position of the Strand N-terminus centroid and the Helix C-terminal centroid (“bottom”). Strand-Helix Twists (S1H/S2H Twist) is the torsion angle that measures the 3D twist using the angle between plane normals between strand 1 or strand 2 and the helix. Plane 1 goes through the Strand N-ter centroid, the Strand C-ter centroid and the Helix N-ter centroid. Plane 2 goes through the Strand C-ter centroid, the Helix N-ter centroid and the Helix C-ter centroid. The internal strand helix angle (SHS angle) is the angle between the vector between the C-ter centroid of strand 1 to the Helix N-terminal centroid, and the vector between the C-ter centroid of strand 2 to the Helix N-terminal centroid. PDB ID: 1HDG (Korndörfer et al., 1995) is used as the representative structure.

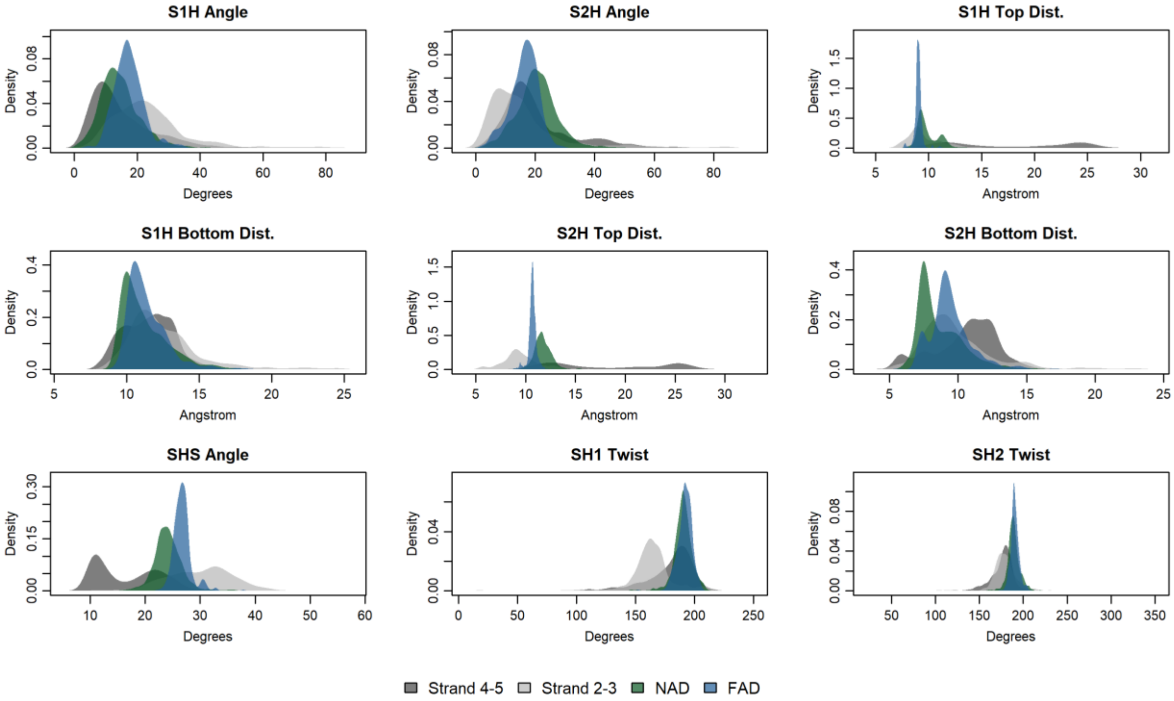


**Supplementary Figure 6: Comparison of the population distribution (Kernel Density Estimates) of all geometric features of the βαβ-region between NAD(P) and FAD superfamilies.** FAD-binding superfamily is shown in blue (n = 458), the NAD(P)-binding superfamily in green (n = 1374) and the β2-β3 segments (n = 669) and the β4-β5 Segments (n = 1241) in light and dark gray, respectively. Overlapping distribution of FAD-binding βαβ and NAD(P)-binding βαβ: S1H Angle = 70%, S2H Angle = 68%, S1H Top Dist. = 45%, S1H Bottom Dist. = 79%, S2H Top Dist. = 32%, S2H Bottom Dist. = 65%, SHS Angle = 42%, S1H Twist = 85%, S2H Twist = 78%.

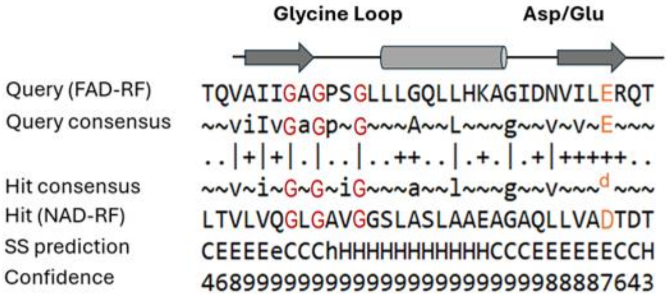


**Supplementary Figure 7: Representative result of HMM-HMM alignment between the NAD(P)-binding and FAD-binding Rossmann fold superfamilies.** HMM-HMM alignment with the lowest E-value (E-value = 0.0016, Probab = 96.06%) was selected. The Query is an FAD-binding protein (PDB ID: 3ICR (Wallen et al., 2009)) and the hit is an NAD(P)-binding protein (PDB ID: 3ON5 (Joint Center for Structural Genomics (JCSG), 2010)). Alignment confidence (0–9) and secondary structure elements (arrows: β-strands; cylinders: α-helices) are indicated. Glycine residues of the Glycine-rich loop (red) and aspartic and glutamic acid residues of the Asp/Glu motif are highlighted in the alignment. No sequence alignments with HMMs were identified between the two superfamilies that reach beyond the first βαβ of either query or hit protein. Full HH-suite output available on request.

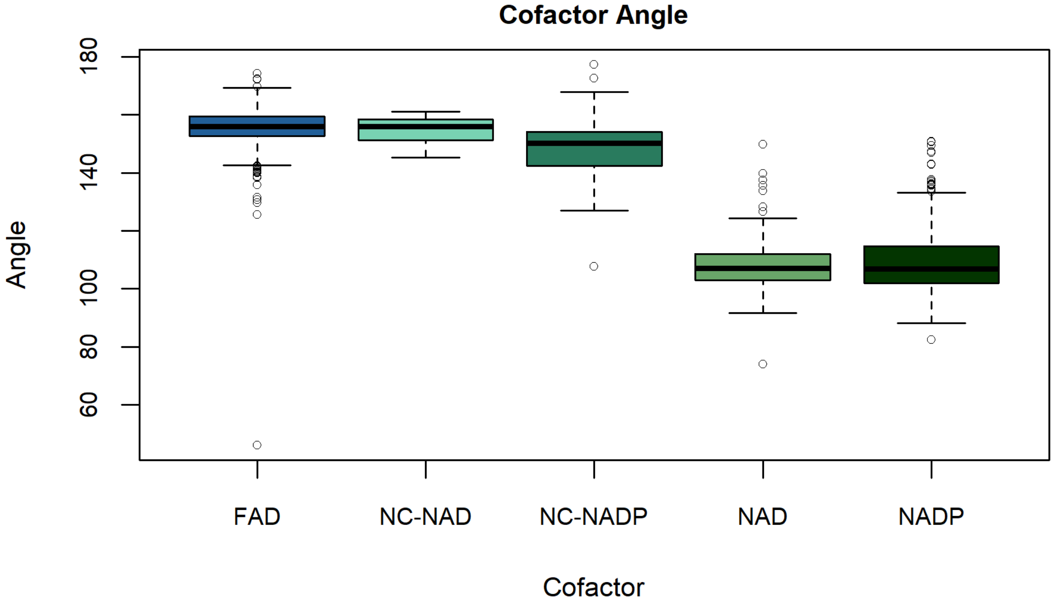


**Supplementary Figure 8: Differences of cofactor conformation of FAD, NAD and NADP in FAD-binding and NAD(P)-binding Rossmann fold proteins.** Cofactor angle is defined using the spatial coordinates of the N9A, PA and N10 atoms for FAD and N9A, PA and N1N atoms for NAD and NADP as listed in PDB files, and measures the relative position of the nicotinamide and flavin moiety as compared to the adenine moiety of the cofactors. Cofactor angles of five different groups are measured: FAD in FAD-binding proteins (blue), NAD and NADP in non-canonical FAD-binding proteins (light and dark turquoise, respectively), as well as NAD and NADP in NAD(P)-binding proteins (light and dark green, respectively).

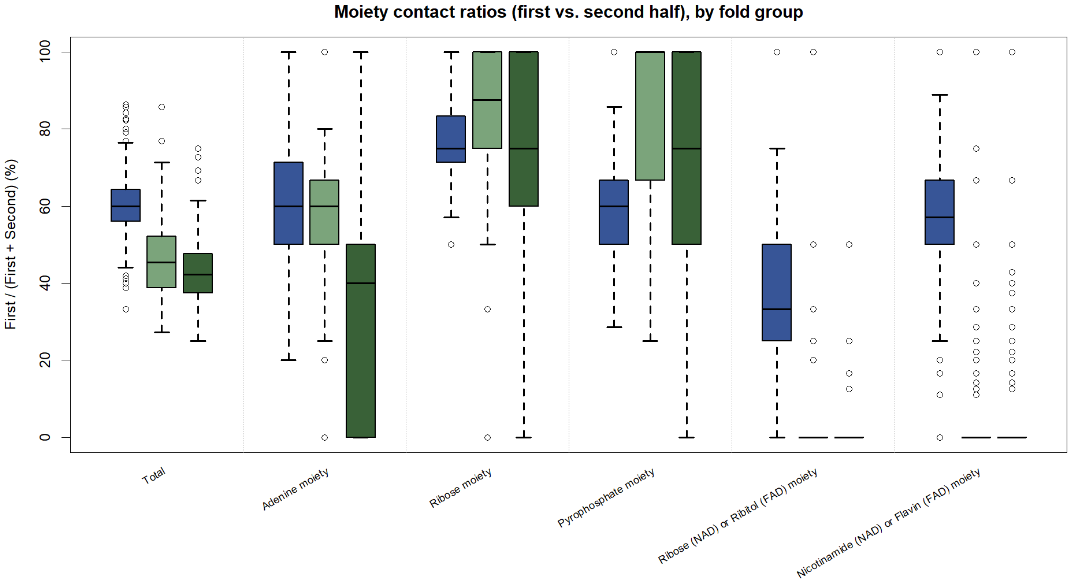


**Supplementary Figure 9: Distribution of residues contacting the cofactor in the first versus second half.** Contact residues are defined as amino acids being within 4 Å of any given moiety of the cofactor. Calculated by taking the percentage of contact residues that bind a specific moiety positioned in the first half over all contact residues with that specific moiety within one protein structure. Analysis was performed on FAD-binding Rossmann fold domains binding FAD (blue) and NAD(P)-binding Rossmann fold domains binding NAD and NADP (light and dark green, respectively).

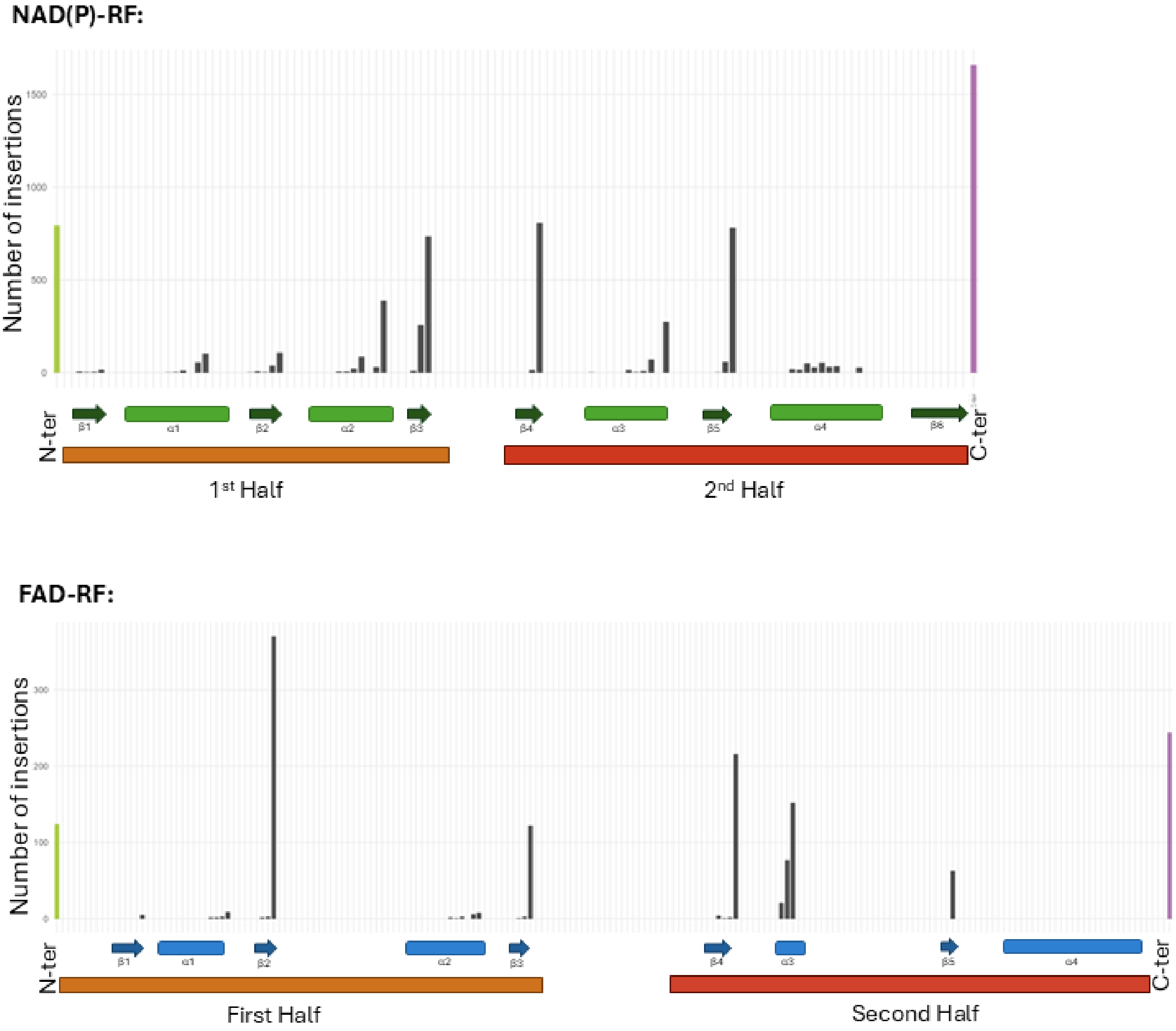


**Supplementary Figure 10: Positional distributions of insertions along the NAD(P)- and FAD-binding Rossmann fold superfamily.** Insertions were identified based on the structural alignment performed for each superfamily (see Methods) using reference structures (NAD(P)= 3qsg, FAD= 7br0). Insertions were defined as regions between N-terminus and C-terminus of the domain to the first and last core secondary structure, as well as between different core secondary structure elements that exceeded the modal length for this region by more than 5 residues. The anchor is the last conserved residue of the preceding secondary structure for internal insertions; for N- and C-terminal insertions the number is shown as separate bars at the two ends of the axis. The x-axis shows the position of insertion based on the secondary structure elements. The y-axis shows the number of insertions at this anchored position across all analyzed domains (nNAD(P)= 1829, nFAD= 507). The secondary structure elements and the half fold assignments below the graph were made based on the reference structure. Insertions within the connection between the two halves were omitted from the figure.

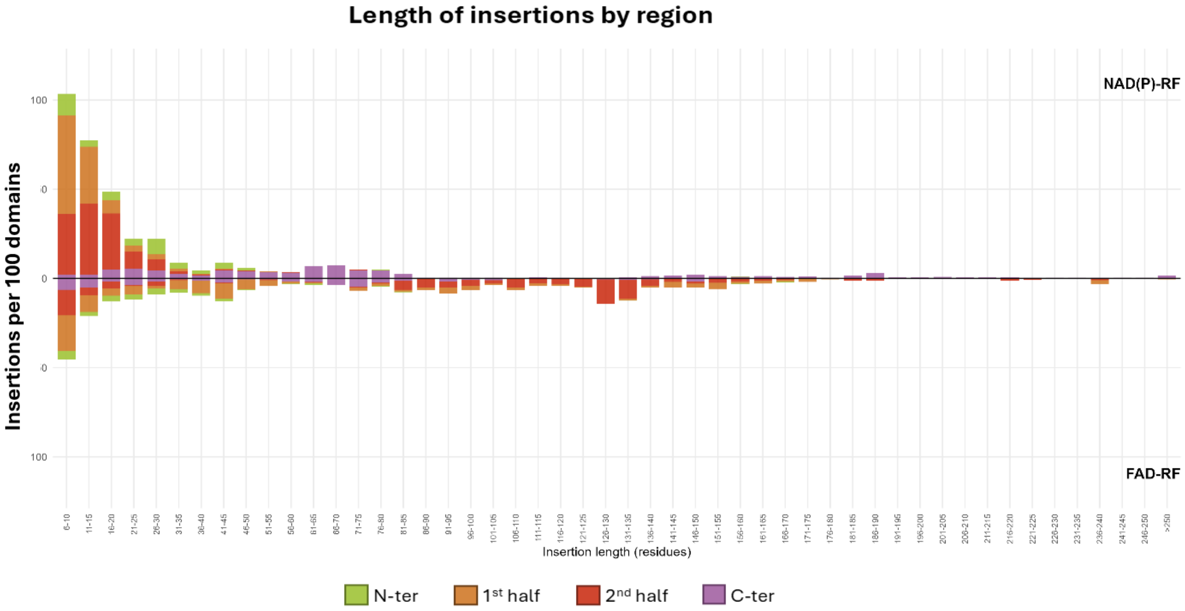



**Supplementary Figure 11: Distribution of insertion lengths by position category in the NAD(P)-binding and FAD-binding Rossmann folds.** For the NAD(P)-binding Rossmann fold (top) short insertions are mainly present internally in the first and second half, while long insertions are predominantly present at the C-terminal. The FAD-binding Rossmann fold (bottom) has long insertions mostly internally within the first and second half, while shorter insertions can be found in all four defined regions. Insertions were defined as regions between core secondary structure elements, or at the N- or C-terminus, whose length exceeded the modal length of that region across all domains of the superfamily by more than 5 residues (see Methods). The x-axis is insertion lengths (residues in excess of the modal length) grouped into bins of 5 residues. The y-axis shows insertions per 100 domains at this length ($n_{NAD(P)} = 1829$, $n_{FAD} = 507$); insertions over 250 aa were pooled into the last bin. Bars are colored by insertion placement (N-terminal insertions in green, C-terminal in purple, Internal First Half in orange, Internal Second Half in red). Insertions within the connection between the two halves were omitted from the figure.

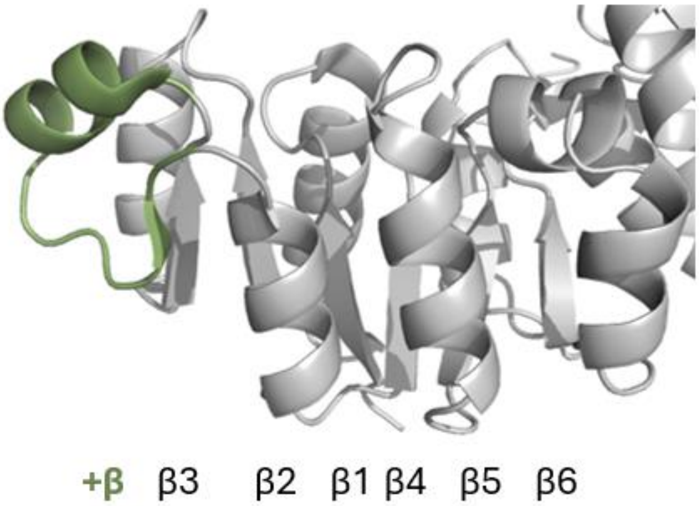



**Supplementary Figure 12: Structure of a NAD(P)-binding Rossmann fold with an inserted β-strand between β3 and the connecting α.** Reference structure of a NAD(P)-binding Rossmann fold (PDB ID: 2C82

(Henriksson et al., 2006)) with an additional β-strand inserted after β3 (in green). Canonical β-strands and the additional β-strand are labeled underneath the structure.

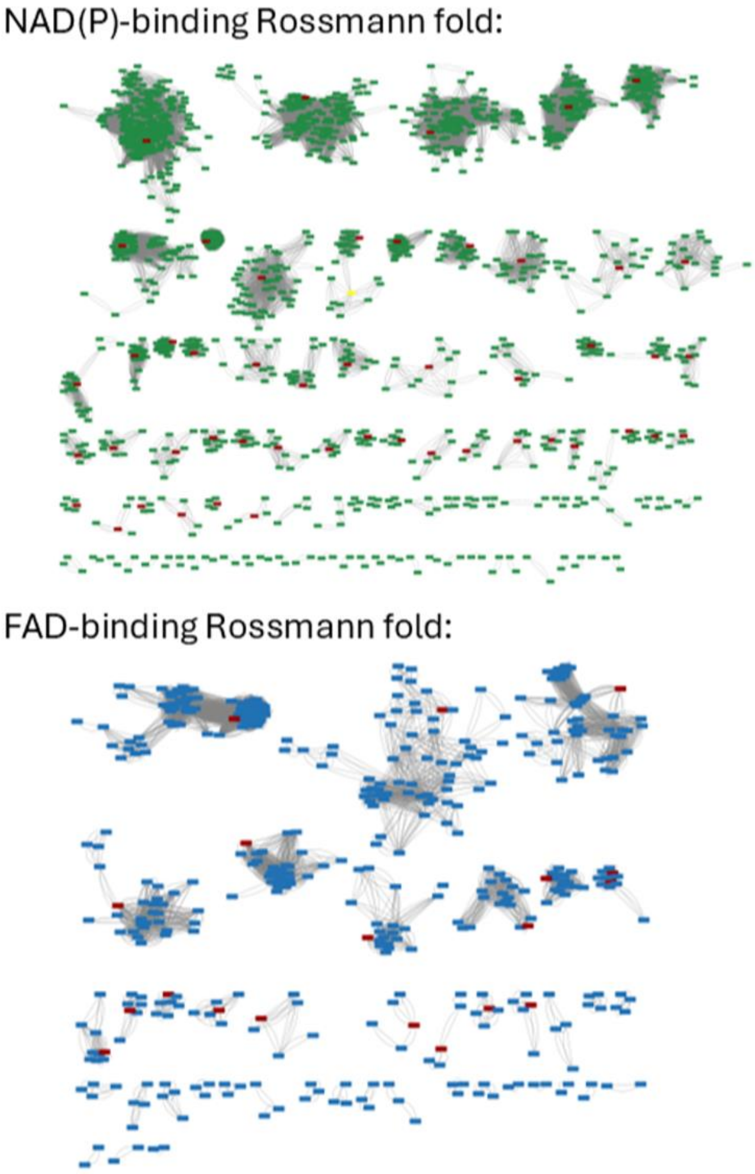


**Supplementary Figure 13: Structural similarity network of domains of the NAD(P)- and FAD-binding Rossmann fold.** Domains from NAD(P)-binding Rossmann fold (top, n= 1829) and FAD-binding Rossmann fold (bottom, n= 507) including inserted domain comparisons were scored using TM-align. Non-canonical FAD-binding domains were treated as inserted domains within the canonical fold, and therefore not included as separate domains. Networks with edges of TM-scores of above 0.8 are displayed within the network in Cytoscape. From each resulting cluster with over 5 members one reference structure was chosen to be displayed in Fig. 6 (nodes colored in red). Nodes from NAD(P)-binding Rossmann fold in green, and FAD-binding Rossmann fold in blue.

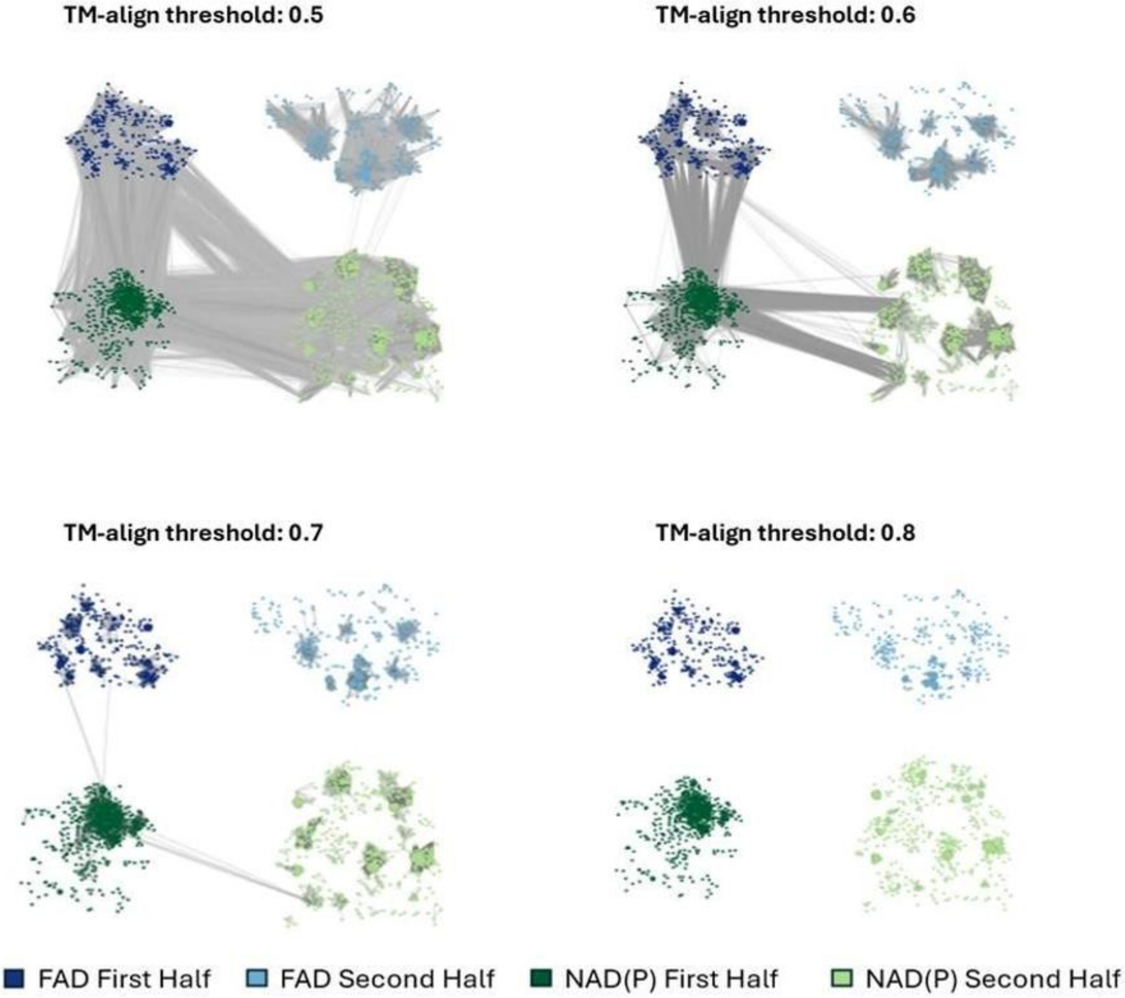


**Supplementary Figure 14: Similarity network of Rossmann fold subdomains with varying TM-align value thresholds.** Number of nodes present in the main text figure was reduced to 40% sequence identity using CD-HIT. Layout of nodes was manually adjusted to show the relationship of TM-scores between the four groups: FAD First Half (Dark blue), FAD Second Half (Light blue), NAD(P) First Half (Dark green), and NAD(P) Second Half (Light green). Clustering of nodes within each group was based on the network with a 0.7 TM-align value threshold and then copied to the 0.5 TM-align value network. Edges are shaded by strength of interaction (low value = light gray, high value = dark gray).

| Feature | Family | n | Median | IQR | Mean | SD | 95% CI of mean |
| --- | --- | --- | --- | --- | --- | --- | --- |
| S1H_Angle | Strand 4-5 | 1,241 | 11.98 | 7.91 – 19.65 | 15.05 | 10.21 | 14.48 – 15.62 |
| | Strand 2-3 | 669 | 21.87 | 15.77 – 28.31 | 23.79 | 12.33 | 22.85 – 24.72 |
| | NAD | 1,374 | 13.66 | 10.27 – 17.68 | 14.47 | 6.26 | 14.14 – 14.81 |
| | FAD | 458 | 17.01 | 14.29 – 19.98 | 17.37 | 4.67 | 16.94 – 17.80 |
| S2H_Angle | Strand 4-5 | 1,241 | 17.29 | 13.08 – 24.72 | 20.87 | 12.29 | 20.18 – 21.55 |
| | Strand 2-3 | 669 | 12.93 | 7.69 – 19.08 | 16.39 | 13.87 | 15.34 – 17.45 |
| | NAD | 1,374 | 20.50 | 16.72 – 24.36 | 20.60 | 6.80 | 20.24 – 20.96 |
| | FAD | 458 | 16.78 | 13.58 – 19.62 | 16.36 | 4.61 | 15.94 – 16.78 |
| S1H_TD | Strand 4-5 | 1,241 | 16.93 | 11.87 – 24.07 | 17.67 | 5.82 | 17.35 – 18.00 |
| | Strand 2-3 | 669 | 9.13 | 8.64 – 10.70 | 9.75 | 2.02 | 9.60 – 9.91 |
| | NAD | 1,374 | 9.59 | 9.22 – 10.79 | 9.96 | 1.07 | 9.91 – 10.02 |
| | FAD | 458 | 9.05 | 8.92 – 9.19 | 9.06 | 0.39 | 9.03 – 9.10 |
| S1H_BD | Strand 4-5 | 1,241 | 11.60 | 10.14 – 12.82 | 11.53 | 1.70 | 11.44 – 11.63 |
| | Strand 2-3 | 669 | 11.97 | 10.90 – 13.58 | 12.57 | 2.58 | 12.37 – 12.77 |
| | NAD | 1,374 | 10.76 | 10.00 – 12.15 | 11.24 | 1.63 | 11.15 – 11.33 |
| | FAD | 458 | 11.05 | 10.44 – 12.10 | 11.43 | 1.36 | 11.31 – 11.56 |
| S2H_TD | Strand 4-5 | 1,241 | 17.22 | 12.83 – 25.01 | 18.32 | 5.79 | 18.00 – 18.64 |
| | Strand 2-3 | 669 | 9.33 | 8.55 – 10.54 | 9.74 | 2.41 | 9.56 – 9.92 |
| | NAD | 1,374 | 11.67 | 11.20 – 12.25 | 11.74 | 0.88 | 11.69 – 11.78 |
| | FAD | 458 | 10.71 | 10.54 – 10.89 | 10.69 | 0.42 | 10.66 – 10.73 |
| S2H_BD | Strand 4-5 | 1,241 | 10.97 | 9.28 – 12.27 | 10.59 | 2.29 | 10.46 – 10.71 |
| | Strand 2-3 | 669 | 9.33 | 8.19 – 10.97 | 9.94 | 2.76 | 9.74 – 10.15 |
| | NAD | 1,374 | 8.07 | 7.47 – 9.68 | 8.69 | 1.68 | 8.61 – 8.78 |
| | FAD | 458 | 9.25 | 8.65 – 10.17 | 9.45 | 1.50 | 9.31 – 9.59 |
| SHS_Angle | Strand 4-5 | 1,241 | 15.77 | 10.93 – 21.86 | 16.93 | 6.37 | 16.57 – 17.28 |
| | Strand 2-3 | 669 | 30.60 | 25.84 – 33.98 | 30.01 | 5.99 | 29.56 – 30.47 |
| | NAD | 1,374 | 23.98 | 22.65 – 25.53 | 24.16 | 2.64 | 24.02 – 24.30 |
| | FAD | 458 | 26.67 | 25.78 – 27.46 | 26.76 | 1.62 | 26.61 – 26.91 |
| SH1_Twi | Strand 4-5 | 1,241 | 184.91 | 171.37 – 192.93 | 179.86 | 19.56 | 178.77 – 180.95 |
| | Strand 2-3 | 669 | 163.65 | 156.56 – 171.61 | 164.15 | 19.81 | 162.65 – 165.66 |
| | NAD | 1,374 | 190.44 | 186.34 – 194.62 | 190.25 | 7.95 | 189.83 – 190.67 |
| | FAD | 458 | 192.28 | 188.54 – 196.11 | 191.89 | 6.00 | 191.34 – 192.44 |
| SH2_Twi | Strand 4-5 | 1,241 | 178.21 | 170.02 – 183.39 | 175.72 | 12.01 | 175.05 – 176.39 |
| | Strand 2-3 | 669 | 178.36 | 171.81 – 185.07 | 178.63 | 17.84 | 177.28 – 179.99 |
| | NAD | 1,374 | 188.66 | 185.23 – 192.46 | 189.07 | 7.20 | 188.69 – 189.45 |
| | FAD | 458 | 190.05 | 187.74 – 193.03 | 190.44 | 4.72 | 190.01 – 190.88 |

**Supplementary Table 1.: Descriptive statistics of the geometric features per βαβ-segment group.** Table shows the total segment count n, the median, the interquartile ranges (IQR), the mean, the standard deviation and the 95% confidence interval (CI) of the mean. NAD and FAD refer to the NAD(P)-binding Rossmann fold and the FAD-binding Rossmann fold respectively. Twist angles were expressed on a 0–360° scale to avoid the discontinuity at ±180°.

| Feature | Strand 4-5 vs Strand 2-3 | Strand 4-5 vs NAD | Strand 4-5 vs FAD | Strand 2-3 vs NAD | Strand 2-3 vs FAD | NAD vs FAD |
| --- | --- | --- | --- | --- | --- | --- |
| S1H_Angle | 0.61 | 0.77 | 0.52 | 0.58 | 0.60 | 0.70 |
| S2H_Angle | 0.74 | 0.69 | 0.73 | 0.54 | 0.58 | 0.68 |
| S1H_TD | 0.35 | 0.28 | 0.08 | 0.64 | 0.39 | 0.45 |
| S1H_BD | 0.81 | 0.74 | 0.71 | 0.71 | 0.73 | 0.79 |
| S2H_TD | 0.28 | 0.32 | 0.14 | 0.29 | 0.25 | 0.32 |
| S2H_BD | 0.63 | 0.48 | 0.52 | 0.72 | 0.79 | 0.65 |
| SHS_Angle | 0.30 | 0.37 | 0.14 | 0.40 | 0.34 | 0.42 |
| SH1_Twi | 0.47 | 0.65 | 0.59 | 0.18 | 0.13 | 0.85 |
| SH2_Twi | 0.82 | 0.41 | 0.30 | 0.45 | 0.35 | 0.78 |

**Supplementary Table 2.: Overlap of the kernel density estimates of each geometric feature for every segment pair.** Measures the shared area under two density curves, 0 = no overlap, 1 = identical distributions. NAD and FAD refer to the NAD(P)-binding Rossmann fold and the FAD-binding Rossmann fold respectively.

| Feature | PC1 (34.2%) | PC2 (27.9%) | PC3 (15.8%) | PC4 (14.3%) | PC5 (2.9%) |
| --- | --- | --- | --- | --- | --- |
| S1H_Angle | 0.09 | 0.42 | 0.50 | 0.22 | -0.45 |
| S2H_Angle | -0.04 | -0.09 | 0.64 | 0.50 | 0.30 |
| S1H_TD | -0.55 | -0.07 | -0.04 | 0.04 | -0.34 |
| S1H_BD | -0.10 | 0.48 | 0.26 | -0.43 | 0.12 |
| S2H_TD | -0.55 | -0.14 | 0.01 | -0.01 | -0.23 |
| S2H_BD | -0.28 | 0.46 | 0.05 | -0.34 | 0.35 |
| SHS_Angle | 0.52 | 0.15 | -0.12 | -0.04 | -0.12 |
| SH1_Twi | 0.00 | -0.48 | 0.35 | -0.32 | 0.39 |
| SH2_Twi | 0.19 | -0.31 | 0.36 | -0.54 | -0.48 |

**Supplementary Table 3.: PCA loadings of the geometric analysis of the 9 features per βαβ-segment group.** Percentages give the variance explained by each PC. Features were standardized to unit variance.

| Comparison | Pillai's trace | Symmetric overlap | 1st in 2nd (%) | 2nd in 1st (%) | p (BH) |
| --- | --- | --- | --- | --- | --- |
| Strand 4-5 vs Strand 2-3 | 0.49 | 0.23 | 33 | 31 | $<0.001$ |
| Strand 4-5 vs NAD | 0.50 | 0.27 | 25 | 97 | $<0.001$ |
| Strand 4-5 vs FAD | 0.40 | 0.10 | 3 | 92 | $<0.001$ |
| Strand 2-3 vs NAD | 0.46 | 0.26 | 25 | 97 | $<0.001$ |
| Strand 2-3 vs FAD | 0.25 | 0.23 | 19 | 100 | $<0.001$ |
| NAD vs FAD | 0.24 | 0.37 | 50 | 92 | $<0.001$ |

**Supplementary Table 4.: Pairwise comparisons of segment groups in PC1-PC2 space.** Table shows Pillai's trace (MANOVA effect size), the symmetric overlap of the 2D kernel densities (0 = none, 1 = identical), the asymmetric containment measuring the percentage of the first segment group’s structures that fall within the 95% highest-density region of the second segment group’s structures ($1^{st}$ in $2^{nd}$) and the reverse ($2^{nd}$ in $1^{st}$), and the p-values BH-corrected for 6 comparisons. NAD and FAD refer to the NAD(P)-binding Rossmann fold and the FAD-binding Rossmann fold respectively.

| Cofactor | n | Median | IQR | Mean | SD | 95% CI of mean |
| --- | --- | --- | --- | --- | --- | --- |
| FAD | 469 | 156.0 | 152.6 – 159.4 | 155.5 | 8.3 | 154.7 – 156.2 |
| NAD | 441 | 107.1 | 103.0 – 112.1 | 107.8 | 7.1 | 107.2 – 108.5 |
| NADP | 347 | 106.9 | 102.0 – 114.6 | 109.7 | 11.2 | 108.5 – 110.9 |
| NC-NAD | 19 | 155.9 | 151.2 – 158.4 | 154.6 | 4.5 | 152.4 – 156.8 |
| NC-NADP | 50 | 150.3 | 142.5 – 154.1 | 148.2 | 11.8 | 144.9 – 151.6 |

**Supplementary Table 5.: Descriptive statistics for cofactor conformation angle per group.** Table shows the count (n) of cofactors analyzed, the median, the interquartile ranges (IQR), the mean, the standard deviation (SD), and the 95% confidence interval (CI) of the mean. FAD refers to FAD cofactor bound in FAD-binding Rossmann fold. NAD and NADP refer to NAD and NADP cofactors bound in the NAD(P)-binding Rossmann fold. NC-NAD and NC-NADP refer to NAD and NADP cofactors bound in the non-canonical FAD-binding Rossmann fold.

| Comparison | Mean diff. | 95% CI of diff. | t | df | p (Holm) | d | 95% CI of d |
| --- | --- | --- | --- | --- | --- | --- | --- |
| FAD vs NAD | 47.7 | 46.7 – 48.7 | 93.79 | 900.2 | <0.001 | 6.19 | 5.88 – 6.50 |
| FAD vs NADP | 45.8 | 44.4 – 47.2 | 64.22 | 605.7 | <0.001 | 4.76 | 4.49 – 5.03 |
| FAD vs NC-NAD | 0.9 | -1.4 – 3.2 | 0.81 | 23.2 | 0.425 | 0.11 | -0.35 – 0.57 |
| FAD vs NC-NADP | 7.3 | 3.8 – 10.7 | 4.25 | 54.2 | <0.001 | 0.84 | 0.54 – 1.14 |
| NAD vs NADP | -1.8 | -3.2 – -0.5 | -2.67 | 552.5 | 0.015 | -0.20 | -0.34 – -0.06 |
| NAD vs NC-NAD | -46.8 | -49.0 – -44.5 | -42.90 | 22.0 | <0.001 | -6.70 | -7.33 – -6.07 |
| NAD vs NC-NADP | -40.4 | -43.8 – -37.0 | -23.71 | 53.0 | <0.001 | -5.26 | -5.71 – -4.82 |
| NADP vs NC-NAD | -44.9 | -47.4 – -42.5 | -37.44 | 32.1 | <0.001 | -4.08 | -4.63 – -3.53 |
| NADP vs NC-NADP | -38.5 | -42.1 – -35.0 | -21.71 | 62.5 | <0.001 | -3.41 | -3.79 – -3.03 |
| NC-NAD vs NC-NADP | 6.4 | 2.5 – 10.3 | 3.24 | 67.0 | 0.006 | 0.62 | 0.08 – 1.15 |

**Supplementary Table 6.: Pairwise comparisons of cofactor angle ($\varepsilon$) between groups.** Table reports the mean difference (first group minus second group, in degrees), the 95% confidence interval (CI) of the mean difference, the t statistic (t), the degrees of freedom (df) and adjusted p-value (p(Holm)) of Welch's t-test (unequal variances), as well as Cohen’s d (mean difference divided by the pooled SD) with 95% CI. p(Holm) adjusts for doing 10 pairwise comparisons. Positive values of the mean difference and Cohen’s d indicate a larger angle in the first group. FAD refers to FAD cofactor bound in FAD-binding Rossmann fold. NAD and NADP refer to NAD and NADP cofactors bound in the NAD(P)-binding Rossmann fold. NC-NAD and NC-NADP refer to NAD and NADP cofactors bound in the non-canonical FAD-binding Rossmann fold.

| | | | First / (first + second) (%) | | | |
| --- | --- | --- | --- | --- | --- | --- |
| **Group** | **Moiety** | **n** | **Mean** | **Median** | **IQR** | **p (BH)** |
| **FAD** | Adenine (ADP moiety) | 404 | 62.0 | 60.0 | 50.0 – 71.4 | $2.27 \times 10^{-35}$ |
| | Ribose (ADP moiety) | 405 | 76.0 | 75.0 | 71.4 – 83.3 | $9.38 \times 10^{-67}$ |
| | Pyrophosphate (ADP moiety) | 405 | 61.5 | 60.0 | 50.0 – 66.7 | $5.07 \times 10^{-44}$ |
| | Ribose / Ribitol | 397 | 34.5 | 33.3 | 25.0 – 50.0 | $1.51 \times 10^{-23}$ |
| | Nicotinamide / Flavin | 403 | 57.5 | 57.1 | 50.0 – 66.7 | $5.94 \times 10^{-15}$ |
| | Total contact residues | 405 | 60.2 | 60.0 | 56.0 – 64.3 | $2.18 \times 10^{-60}$ |
| **NAD** | Adenine (ADP moiety) | 435 | 55.4 | 60.0 | 50.0 – 66.7 | $2.52 \times 10^{-12}$ |
| | Ribose (ADP moiety) | 436 | 86.2 | 87.5 | 75.0 – 100.0 | $7.45 \times 10^{-71}$ |
| | Pyrophosphate (ADP moiety) | 437 | 83.6 | 100.0 | 66.7 – 100.0 | $1.66 \times 10^{-67}$ |
| | Ribose / Ribitol | 430 | 1.0 | 0.0 | 0.0 – 0.0 | $1.23 \times 10^{-90}$ |
| | Nicotinamide / Flavin | 423 | 7.0 | 0.0 | 0.0 – 0.0 | $5.83 \times 10^{-77}$ |
| | Total contact residues | 437 | 45.6 | 45.5 | 38.9 – 52.2 | $6.39 \times 10^{-24}$ |
| **NADP** | Adenine (ADP moiety) | 339 | 35.2 | 40.0 | 0.0 – 50.0 | $2.65 \times 10^{-17}$ |
| | Ribose (ADP moiety) | 340 | 75.2 | 75.0 | 60.0 – 100.0 | $1.04 \times 10^{-36}$ |
| | Pyrophosphate (ADP moiety) | 345 | 75.1 | 75.0 | 50.0 – 100.0 | $8.35 \times 10^{-41}$ |
| | Ribose / Ribitol | 337 | 0.4 | 0.0 | 0.0 – 0.0 | $2.01 \times 10^{-73}$ |
| | Nicotinamide / Flavin | 334 | 5.6 | 0.0 | 0.0 – 0.0 | $1.62 \times 10^{-63}$ |
| | Total contact residues | 346 | 42.9 | 42.3 | 37.5 – 47.6 | $6.74 \times 10^{-33}$ |

**Supplementary Table 7.: Descriptive statistics of the ratio of contact residues for each moiety that binds in the First vs the Second Half.** Contact residues are residues with at least one heavy atom within 4.0 Å of a heavy atom of the nucleotide cofactor (FAD in FAD-binding Rossmann fold domains, or NAD and NADP in NAD(P)-binding Rossmann fold domains). The contact residue was assigned to the closest cofactor moiety and to the First or Second Half of the fold according to the half designations in **Fig. 2**. For each domain structure, the fraction of contact residues in the First Half was calculated as $n_{First}/(n_{First} + n_{Second})$, values with no second-half contacts were set to 100% first half. Table reports the count of analyzed cofactor moieties (n), the mean, median, and interquartile ranges (IQR) of the ratio of residues contacting the cofactor moiety positioned in the first half compared to the number of all contacting residues. P-values are from one-sample Wilcoxon signed-rank tests against an even 50% split and are Benjamini-Hochberg adjusted for multiple comparisons. Total contact residues refers to all cofactor-contacting residues combined. All statistics were calculated in R.

| Group | Region | Modal length | Domains with insertion | % of domains | Median excess | Q1 | Q3 | IQR |
| --- | --- | --- | --- | --- | --- | --- | --- | --- |
| **NAD(P)-RF** | N-ter | 2 | 775 | 42.4 | 23.0 | 10.0 | 30.0 | 20.0 |
| | β2 → α2 | 5 | 123 | 6.7 | 10.0 | 7.5 | 14.0 | 6.5 |
| | α2 → β3 | 4 | 526 | 28.8 | 9.0 | 7.0 | 12.0 | 5.0 |
| | β3 → Connection | 3 | 768 | 42.0 | 7.0 | 7.0 | 10.0 | 3.0 |
| | β4 → α3 | 4 | 822 | 44.9 | 16.0 | 14.0 | 20.0 | 6.0 |
| | α3 → β5 | 5 | 367 | 20.1 | 7.0 | 6.0 | 8.0 | 2.0 |
| | β5 → α4 | 6 | 834 | 45.6 | 15.0 | 15.0 | 20.0 | 5.0 |
| | α4 → β6 | 7 | 262 | 14.3 | 9.0 | 7.0 | 13.0 | 6.0 |
| | C-ter | 0 | 1,639 | 89.6 | 66.0 | 41.0 | 136.0 | 95.0 |
| **FAD-RF** | N-ter | 2 | 123 | 24.3 | 24.0 | 14.0 | 36.0 | 22.0 |
| | β2 → α2 | 26 | 375 | 74.0 | 58.0 | 40.0 | 136.0 | 96.0 |
| | α2 → β3 | 4 | 20 | 3.9 | 11.0 | 8.8 | 13.0 | 4.2 |
| | β3 → Connection | 4 | 1 | 0.2 | 52.0 | 52.0 | 52.0 | 0.0 |
| | β4 → α3 | 7 | 198 | 39.1 | 129.5 | 116.2 | 133.0 | 16.8 |
| | α3 → β5 | 24 | 250 | 49.3 | 107.0 | 88.0 | 139.8 | 51.8 |
| | β4 → β5 (all) | 33 | 449 | 88.6 | 128.0 | 106.0 | 140.0 | 34.0 |
| | β5 → α4 | 11 | 63 | 12.4 | 8.0 | 8.0 | 9.0 | 1.0 |
| | C-ter | 7 | 220 | 43.4 | 57.0 | 19.5 | 76.5 | 57.0 |
| **NC FAD-RF** | N-ter → β5′ | 13 | 9 | 5.3 | 9.0 | 6.0 | 12.0 | 6.0 |
| | β5′ → α4′ | 2 | 0 | 0.0 | – | – | – | – |
| | β2′ → α2′ | 13 | 16 | 9.4 | 80.5 | 57.0 | 82.0 | 25.0 |
| | α2′ → β3′ | 4 | 4 | 2.3 | 10.0 | 9.8 | 10.5 | 0.8 |
| | β3′ → Connection | 4 | 0 | 0.0 | – | – | – | – |
| | β4′ → C-ter | 3 | 5 | 2.9 | 8.0 | 6.0 | 9.0 | 3.0 |

**Supplementary Table 8.: Number and length of insertions by inter-secondary structure region.** Insertions were identified based on the structural alignment within canonical FAD-binding (FAD), canonical NAD(P)-binding, and non-canonical FAD-binding (NC-FAD) Rossmann fold domains. Insertions were defined as regions between core secondary structure elements, or at the N- or C-terminus, whose length exceeded the modal length of that region across all domains of the group by more than 5 residues (see Methods). "Regions" are the stretches between two core secondary structure elements of the fold, or between an element and the terminus, in which the insertions were measured. Lengths were calculated from residue numbers, so residues of excised inserted domains count toward the region they were excised from. The “Modal length” is the length between the two secondary structural elements, or the structural element and the terminus, that is the most common across domains at or below the median. Domains with insertions is the total count of domains that contain an insertion within this region (total domain count: $n_{NAD(P)} = 1829$, $n_{FAD} = 507$, $n_{NC\text{-}FAD} = 171$). “% of domains” is the percentage of the total number of domains that contain an insertion within this region. Median excess is the median length of the insertions above the modal length. Q1, Q3 and IQR describe the first and third quartiles and the interquartile range of the excess length of the insertions. Median excess and interquartile range (IQR) were calculated in R. For the canonical FAD-binding Rossmann fold α3 is positionally variable, and the β4 to α3 and α3 to β5 rows only count domains where α3 aligns to its conserved position, which underestimates the number of insertions in this region. The β4 to β5 (all) row therefore reports all domains with an insertion anywhere between β4 and β5. For the permuted non-canonical FAD-binding Rossmann fold domains β-strands and α-helices were labeled using the positionally equivalent numbering of the canonical FAD-binding Rossmann fold. The β4′ to α3′ region of the non-canonical FAD-binding fold could not be quantified as α3 is not structurally conserved and therefore not used as an anchor and as the β4′ to β5′ stretch corresponds to the permutation site.

| | | Main Ref. | | Test Ref. 1 | | Test Ref. 2 | | Test Ref. 3 | |
|---|---|---|---|---|---|---|---|---|---|
| Group | Region | Median | Modal length | Median | Modal length | Median | Modal length | Median | Modal length |
| NAD(P)-binding RF | N-ter | 6 | 2 | 6 | 2 | 6 | 3 | 6 | 3 |
| | β2 → α2 | 6 | 5 | 5 | 5 | 4 | 4 | 4 | 4 |
| | α2 → β3 | 7 | 4 | 6 | 4 | 8 | 4 | 6 | 3 |
| | β3 → Con | 8 | 3 | 7 | 2 | 13 | 4 | 5 | 2 |
| | β4 → α3 | 6 | 4 | 9 | 4 | 10 | 5 | 11 | 5 |
| | α3 → β5 | 6 | 5 | 6 | 6 | 6 | 5 | 6 | 6 |
| | β5 → α4 | 10 | 6 | 11 | 6 | 9 | 4 | 8 | 4 |
| | α4 → β6 | 7 | 7 | 8 | 7 | 6 | 6 | 6 | 6 |
| | C-ter | 64 | 0 | 64 | 0 | 65 | 0 | 63 | 0 |
| FAD-binding RF | N-ter | 4 | 2 | 6 | 3 | 6 | 3 | 4 | 3 |
| | β2 → α2 | 70 | 26 | 68 | 26 | 72 | 27 | 68.5 | 26 |
| | α2 → β3 | 4 | 4 | 3 | 3 | 4 | 4 | 5 | 3 |
| | β3 → Con | 4 | 4 | 4 | 4 | 4 | 4 | 4 | 4 |
| | β4 → α3 | 10 | 7 | 15 | 9 | 10 | 7 | 9 | 6 |
| | α3 → β5 | 110 | 24 | 109 | 25 | 114 | 24 | 114 | 25 |
| | β4 → β5 (all) | 162 | 33 | 162 | 35 | 162 | 32 | 162 | 33 |
| | β5 → α4 | 12 | 11 | 12 | 10 | 14 | 11 | 12 | 11 |
| | C-ter | 11 | 7 | 10 | 6 | 11 | 7 | 10 | 7 |
| NC FAD-binding RF | N-ter | 13 | 13 | 13 | 13 | 13 | 13 | 13 | 13 |
| | β5′ → α4′ | 4 | 2 | 2 | 2 | 2 | 2 | 4 | 4 |
| | β2′→ α2′ | 13 | 13 | 11 | 11 | 11 | 11 | 16 | 16 |
| | α2′→ β3′ | 4 | 4 | 3 | 3 | 4 | 4 | 3 | 3 |
| | β3′ → Con | 4 | 4 | 4 | 4 | 4 | 4 | 4 | 4 |
| | C-ter | 3 | 3 | 3 | 3 | 3 | 3 | 3 | 3 |

**Supplementary Table 9: Comparison of the median and modal lengths between the main reference and the additional references for the structural alignment**. “Regions” are defined as the regions between the last anchor (conserved residue within a core secondary structure element) of one secondary structural element to the first anchor of the next secondary structure element, or, for the terminal regions, the regions between the first residue of the domain and the first anchor, and the last anchor to the last residue of the domain. Lengths are given in residues and calculated from residue numbers. The median length of each region is calculated using all domains within the group (NAD(P)-binding RF, FAD-binding RF and non-canonical (NC) FAD-binding RF) for each alignment. The modal length for this region is the most common length among domains at or below the median and is used to call insertions. Modal lengths agree within 3 residues between references for all regions except between β2′ to α2′ in the non-canonical FAD-binding Rossmann fold, where the start of α2′ is only weakly conserved in each reference, so that the first anchor shifts by a few residues across alignments. The modal length is usually within a couple of residues of the median length. However, for regions where a high percentage of domains contain large insertions (e.g. β2 to α2, β4 to β5 in the FAD-binding RF, or the C-terminal region in the NAD(P)-binding RF), the median length itself includes insertions; using it as the baseline would therefore underestimate the size and frequency of insertions in these regions. The additional test references were as follows: for NAD(P)-binding RF: 3E8X (Test Ref. 1, Osipiuk et al., 2008), 4AFN (Test Ref. 2, Cukier et al., 2013), 3SVT (Test Ref. 3, Baugh et al., 2015); for the FAD-binding RF: 7P9D (Test Ref. 1, Marchetti et al., 2022), 1NG3 (Test Ref.2, Settembre et al., 2003), 5YGQ (Test Ref. 3, Seo et al., 2020); and for the non-canonical FAD-binding RF:

5V36 (Test Ref. 1, Inniss et al., 2025), 4JDR (Test Ref. 2, Chandrasekhar et al., 2013), 5JRI (Test Ref. 3, Buey et al., 2017).

| | | Main reference | | Test Ref. 1 | | Test Ref. 2 | | Test Ref. 3 | |
|---|---|---|---|---|---|---|---|---|---|
| | | % of domains | Median Excess | % of domains | Median Excess | % of domains | Median Excess | % of domains | Median Excess |
| NAD(P)-binding RF | N-ter | 42.4 | 23.0 | 43.1 | 23.0 | 36.8 | 23.0 | 37.3 | 24.0 |
| | β2 → α2 | 6.7 | 10.0 | 6.9 | 9.0 | 5.9 | 9.0 | 5.9 | 9.0 |
| | α2 → β3 | 28.8 | 9.0 | 24.8 | 10.0 | 33.1 | 9.0 | 32.4 | 9.0 |
| | β3 → Con | 42.0 | 7.0 | 44.5 | 7.0 | 52.4 | 11.0 | 38.7 | 6.0 |
| | β4 → α3 | 44.9 | 16.0 | 49.0 | 16.0 | 49.2 | 18.0 | 50.7 | 21.0 |
| | α3 → β5 | 20.1 | 7.0 | 6.2 | 8.0 | 6.1 | 8.0 | 3.8 | 8.0 |
| | β5 → α4 | 45.6 | 15.0 | 47.2 | 14.0 | 47.1 | 16.0 | 46.6 | 16.0 |
| | α4 → β6 | 14.3 | 9.0 | 10.4 | 11.5 | 10.9 | 13.0 | 11.0 | 12.0 |
| | C-ter | 89.6 | 66.0 | 89.2 | 66.0 | 89.0 | 67.0 | 89.0 | 65.0 |
| FAD-binding RF | N-ter | 24.3 | 24.0 | 26.4 | 22.5 | 19.9 | 17.0 | 22.5 | 25.0 |
| | β2 → α2 | 74.0 | 58.0 | 74.0 | 57.0 | 75.0 | 56.5 | 76.1 | 55.5 |
| | α2 → β3 | 3.9 | 11.0 | 3.0 | 11.0 | 2.0 | 9.5 | 10.7 | 7.0 |
| | β3 → Con | 0.2 | 52.0 | 0.2 | 53.0 | 0.8 | 19.5 | 0.2 | 52.0 |
| | β4 → α3 | 39.1 | 129.0 | 43.0 | 128.0 | 26.4 | 130.0 | 32.9 | 129.0 |
| | α3 → β5 | 49.3 | 107.0 | 49.1 | 107.0 | 39.3 | 107.0 | 53.6 | 106.0 |
| | β4 → β5 (all) | 88.6 | 129.5 | 88.6 | 127.0 | 89.3 | 130.0 | 88.4 | 129.0 |
| | β5 → α4 | 12.4 | 8.0 | 13.4 | 9.0 | 20.7 | 9.0 | 14.0 | 8.0 |
| | C-ter | 43.4 | 57.0 | 42.0 | 59.0 | 46.4 | 58.0 | 43.0 | 58.0 |
| NC FAD-binding RF | N-ter | 5.3 | 9.0 | 5.3 | 9.0 | 5.3 | 8.0 | 5.3 | 12.0 |
| | β5′ → α4′ | 0.0 | - | 0.6 | 6.0 | 0.0 | - | 1.8 | 8.0 |
| | β2′→ α2′ | 9.4 | 80.5 | 9.4 | 83.0 | 8.2 | 83.5 | 5.3 | 112.0 |
| | α2′→ β3′ | 2.3 | 10.0 | 2.3 | 10.5 | 2.3 | 9.5 | 2.9 | 9.0 |
| | β3′ → Con | 0.0 | - | 0.0 | - | 0.0 | - | 0.6 | 17.0 |
| | C-ter | 2.9 | 8.0 | 2.9 | 8.0 | 2.9 | 8.0 | 1.8 | 9.0 |

**Supplementary Table 10: Comparison of the insertion analysis when using other reference structures for the structural alignment.** To ensure that the choice of reference structure for the structural alignment of the three groups (NAD(P)-binding, FAD-binding and non-canonical FAD-binding Rossmann fold) does not influence the results of the insertion analysis, structural alignment was repeated with three more reference structures. Additional reference structures were chosen with an emphasis on high alignment quality (<10% poorly aligned structures, alignment quality > 0.5), as well as ensuring variety in structures through different domain lengths and variation in ECOD assigned family, if possible. For both the FAD-binding and the non-canonical FAD-binding Rossmann fold members of only two ECOD families showed high alignment quality. The following test references were chosen: NAD(P)-binding RF: 3E8X (Test Ref. 1), 4AFN (Test Ref. 2), 3SVT (Test Ref. 3); FAD-binding RF: 7P9D (Test Ref. 1), 1NG3 (Test Ref. 2), 5YGQ (Test Ref. 3); Non-canonical FAD-binding RF: 5V36 (Test Ref. 1), 4JDR (Test Ref. 2), 5JRI (Test Ref. 3). Structural alignments, scaffold assignment and insertion analysis were performed using the 9 additional structures as described in the methods. Table shows the comparison of the percentage of domains that carry an insertion at a specific region as well as the median excess length of the insertion between the main reference and the additional references. Changes in percentage or length that vary strongly between references are highlighted in orange. The difference in the result from the α3 to β5 region in the NAD(P)-binding Rossmann fold proteins can be attributed to the compact structure of the main reference. The three additional reference structures chosen have a longer α3 helix, and the last anchor of α3 is assigned later. As many insertions here are short (around the 5-residue cutoff), this lowers the counts of insertions at this position and even further decreases the number of internal insertions in the NAD(P)-binding Rossmann fold. The other discrepancy identifiable is between β4 to α3 and α3 to β5 of the main reference and the second additional reference in the FAD-binding Rossmann fold. This is caused by α3 in this alignment being less positionally conserved. The percentage of domains with an insertion anywhere between β4 and β5 (β4 → β5 (all)) is therefore also reported, which is consistent across references. The median length of the insertions in these positions remains largely the same. Additionally, the median excess in the β3 to the connection is inconsistent in the test reference 2, as the large median relies on a small number of domains. Lastly, the longer median excess in the third test reference from the non-canonical Rossmann fold between $\beta2'$ and $\alpha2'$ is caused by longer modal loop length discussed in **SI Appendix Table S9**, resulting in fewer short insertions passing the cut-off.

| Subdomain | Cluster | Reference | Subdomain | Cluster | Reference |
|---|---|---|---|---|---|
| FAD First | 1 | (Tararina et al., 2016) | FAD First | 2 | (Nakajima et al., 2022) |
| FAD First | 3 | (Siebold et al., 2005) | FAD Second | 4 | (Parsonage et al., 2016) |
| FAD Second | 5 | (Atkin et al., 2008) | FAD Second | 6 | (Ju et al., 2016) |
| FAD Second | 7 | (W. Wang et al., 2019) | FAD Second | 8 | (Moritzer et al., 2019) |
| FAD Second | 9 | (Lončar et al., 2019) | FAD Second | 10 | (Zhang et al., 2019) |
| FAD Second | 11 | (Ignatev et al., 2008) | FAD Second | 12 | (Seattle Structural Genomics Center for Infectious Disease (SSGCID), 2018) |
| FAD Second | 13 | (Tsunematsu et al., 2021) | | | |
| NAD First | 1 | (Satyanarayana et al., 2009) | NAD First | 2 | (L. Wang & Tonggu, 2020) |
| NAD First | 3 | (Keatinge-Clay & Stroud, 2006) | NAD First | 4 | (Huang et al., 2020) |
| NAD First | 5 | (Burk et al., 2007) | NAD First | 6 | (Gu et al., 2015) |
| NAD Second | 7 | (Shi et al., 2017) | NAD Second | 8 | (Bowyer et al., 2009) |
| NAD Second | 9 | (Cuff et al., 2006) | NAD Second | 10 | (Franklin et al., 2015) |
| NAD Second | 11 | (Minasov et al., 2011) | NAD Second | 12 | (Gunka et al., 2010) |
| NAD Second | 13 | (Cheng et al., 2007) | NAD Second | 14 | (Stanitzek et al., 2004) |
| NAD Second | 15 | (Tereshko et al., 2004) | NAD Second | 16 | (Jiang et al., 2001) |
| NAD Second | 17 | (Dow et al., 2016) | NAD Second | 18 | (Fujishiro et al., 2016) |
| NAD Second | 19 | (Gu et al., 2015) | NAD Second | 20 | (Gu et al., 2015) |
| NAD Second | 21 | (Joint Center for Structural Genomics (JCSG), 2013) | NAD Second | 22 | (Joint Center for Structural Genomics (JCSG), 2010a) |

**Supplementary Table 11.: Reference list for Figure S2 and S3.**

### SI References


Atkin, K. E., Reiss, R., Koehler, V., Bailey, K. R., Hart, S., Turkenburg, J. P., Turner, N. J., Brzozowski, A. M., & Grogan, G. (2008). The Structure of Monoamine Oxidase from Aspergillus niger Provides a Molecular Context for Improvements in Activity Obtained by Directed Evolution. *Journal of Molecular Biology*, *384*(5), 1218–1231. https://doi.org/10.1016/j.jmb.2008.09.090

Baugh, L., Phan, I., Begley, D. W., Clifton, M. C., Armour, B., Dranow, D. M., Taylor, B. M., Muruthi, M. M., Abendroth, J., Fairman, J. W., Fox, D., Dieterich, S. H., Staker, B. L., Gardberg, A. S., Choi, R., Hewitt, S. N., Napuli, A. J., Myers, J., Barrett, L. K., … Myler, P. J. (2015). Increasing the structural coverage of tuberculosis drug targets. *Tuberculosis*, *95*(2), 142–148. https://doi.org/10.1016/j.tube.2014.12.003

Bowyer, A., Mikolajek, H., Stuart, J. W., Wood, S. P., Jamil, F., Rashid, N., Akhtar, M., & Cooper, J. B. (2009). Structure and function of the l-threonine dehydrogenase (TkTDH) from the hyperthermophilic archaeon Thermococcus kodakaraensis. *Journal of Structural Biology*, *168*(2), 294–304. https://doi.org/10.1016/j.jsb.2009.07.011

Buey, R. M., Arellano, J. B., López-Maury, L., Galindo-Trigo, S., Velázquez-Campoy, A., Revuelta, J. L., De Pereda, J. M., Florencio, F. J., Schürmann, P., Buchanan, B. B., & Balsera, M. (2017). Unprecedented pathway of reducing equivalents in a diflavin-linked disulfide oxidoreductase. *Proceedings of the National Academy of Sciences*, *114*(48), 12725–12730. https://doi.org/10.1073/pnas.1713698114

Burk, D. L., Hwang, J., Kwok, E., Marrone, L., Goodfellow, V., Dmitrienko, G. I., & Berghuis, A. M. (2007). Structural Studies of the Final Enzyme in the α-Aminoadipate Pathway-Saccharopine Dehydrogenase from Saccharomyces cerevisiae. *Journal of Molecular Biology*, *373*(3), 745–754. https://doi.org/10.1016/j.jmb.2007.08.044

Chandrasekhar, K., Wang, J., Arjunan, P., Sax, M., Park, Y.-H., Nemeria, N. S., Kumaran, S., Song, J., Jordan, F., & Furey, W. (2013). Insight to the Interaction of the Dihydrolipoamide Acetyltransferase (E2) Core with the Peripheral Components in the Escherichia coli Pyruvate Dehydrogenase Complex via Multifaceted Structural Approaches. *Journal of Biological Chemistry*, *288*(21), 15402–15417. https://doi.org/10.1074/jbc.M113.466789

Cheng, Z., Sun, L., He, J., & Gong, W. (2007). Crystal structure of human μ-crystallin complexed with NADPH. *Protein Science*, *16*(2), 329–335. https://doi.org/10.1110/ps.062556907

Cuff, M. E., Evdokimova, E., Kudritska, M., Edwards, A., Savchenko, A., Joachimiak, A., & Midwest Center for Structural Genomics (MCSG). (2006). *The structure of a probable aspartate-semialdehyde dehydrogenase from Pseudomonas aeruginosa: 2hjs* [Data set]. https://doi.org/10.2210/pdb2hjs/pdb

Cukier, C. D., Hope, A. G., Elamin, A. A., Moynie, L., Schnell, R., Schach, S., Kneuper, H., Singh, M., Naismith, J. H., Lindqvist, Y., Gray, D. W., & Schneider, G. (2013). Discovery of an allosteric inhibitor binding site in 3-Oxo-acyl-ACP reductase from *Pseudomonas aeruginosa*. *ACS Chemical Biology*, *8*(11), 2518–2527. https://doi.org/10.1021/cb4005063

Dalhus, B., Saarinen, M., Sauer, U. H., Eklund, P., Johansson, K., Karlsson, A., Ramaswamy, S., Bjørk, A., Synstad, B., Naterstad, K., Sirevåg, R., & Eklund, H. (2002). Structural Basis for Thermophilic Protein Stability: Structures of Thermophilic and Mesophilic

Malate Dehydrogenases. *Journal of Molecular Biology*, *318*(3), 707–721. https://doi.org/10.1016/S0022-2836(02)00050-5

Dow, G. T., Thoden, J. B., & Holden, H. M. (2016). Structural studies on KijD1, a sugar *C* -3′-methyltransferase. *Protein Science*, *25*(12), 2282–2289. https://doi.org/10.1002/pro.3034

Franklin, M. C., Cheung, J., Rudolph, M. J., Burshteyn, F., Cassidy, M., Gary, E., Hillerich, B., Yao, Z., Carlier, P. R., Totrov, M., & Love, J. D. (2015). Structural genomics for drug design against the pathogen *Coxiella burnetii*. *Proteins: Structure, Function, and Bioinformatics*, *83*(12), 2124–2136. https://doi.org/10.1002/prot.24841

Fujishiro, T., Bai, L., Xu, T., Xie, X., Schick, M., Kahnt, J., Rother, M., Hu, X., Ermler, U., & Shima, S. (2016). Identification of HcgC as a SAM-Dependent Pyridinol Methyltransferase in [Fe]-Hydrogenase Cofactor Biosynthesis. *Angewandte Chemie International Edition*, *55*(33), 9648–9651. https://doi.org/10.1002/anie.201604352

Gu, S., Sushko, O., Deery, E., Warren, M. J., & Pickersgill, R. W. (2015). Crystal structure of CobK reveals strand-swapping between Rossmann-fold domains and molecular basis of the reduced precorrin product trap. *Scientific Reports*, *5*(1), 16943. https://doi.org/10.1038/srep16943

Gunka, K., Newman, J. A., Commichau, F. M., Herzberg, C., Rodrigues, C., Hewitt, L., Lewis, R. J., & Stülke, J. (2010). Functional Dissection of a Trigger Enzyme: Mutations of the Bacillus subtilis Glutamate Dehydrogenase RocG That Affect Differentially Its Catalytic Activity and Regulatory Properties. *Journal of Molecular Biology*, *400*(4), 815–827. https://doi.org/10.1016/j.jmb.2010.05.055

Henriksson, L. M., Björkelid, C., Mowbray, S. L., & Unge, T. (2006). The 1.9 Å resolution structure of *Mycobacterium tuberculosis* 1-deoxy- D -xylulose 5-phosphate reductoisomerase, a potential drug target. *Acta Crystallographica Section D Biological Crystallography*, *62*(7), 807–813. https://doi.org/10.1107/S0907444906019196

Huang, G., Wagner, T., Demmer, U., Warkentin, E., Ermler, U., & Shima, S. (2020). The Hydride Transfer Process in NADP-dependent Methylene-tetrahydromethanopterin Dehydrogenase. *Journal of Molecular Biology*, *432*(7), 2042–2054. https://doi.org/10.1016/j.jmb.2020.01.042

Ignatev, A., Kravchenko, S., Rak, A., Goody, R. S., & Pylypenko, O. (2008). A Structural Model of the GDP Dissociation Inhibitor Rab Membrane Extraction Mechanism. *Journal of Biological Chemistry*, *283*(26), 18377–18384. https://doi.org/10.1074/jbc.M709718200

Inniss, N. L., Minasov, G., Chang, C., Tan, K., Kim, Y., Maltseva, N., Stogios, P., Filippova, E., Michalska, K., Osipiuk, J., Jaroszewki, L., Godzik, A., Savchenko, A., Joachimiak, A., Anderson, W. F., Satchell, K. J. F., & the Center for Structural Biology of Infectious Diseases Team members. (2025). Structural genomics of bacterial drug targets: Application of a high-throughput pipeline to solve 58 protein structures from pathogenic and related bacteria. *Microbiology Resource Announcements*, *14*(6), e00200-25. https://doi.org/10.1128/mra.00200-25

Jiang, J.-S., Manning, N. O., Burley, S. K., & New York SGX Research Center for Structural Genomics (NYSGXRC). (2001). *Crystal structure of yeast ynu0, YNL200c: 1jzt* [Data set]. https://doi.org/10.2210/pdb1jzt/pdb

Joint Center for Structural Genomics (JCSG). (2010). *Crystal structure of a xanthine dehydrogenase (BH1974) from Bacillus halodurans at 2.80 A resolution: 3on5* [Data set]. https://doi.org/10.2210/pdb3ON5/pdb

Joint Center for Structural Genomics (JCSG). (2013). *Crystal structure of a DUF1343 family protein (BF0371) from Bacteroides fragilis NCTC 9343 at 1.65 A resolution: 4k05* [Data set]. https://doi.org/10.2210/pdb4k05/pdb

Ju, Y., Tong, S., Gao, Y., Zhao, W., Liu, Q., Gu, Q., Xu, J., Niu, L., Teng, M., & Zhou, H. (2016). Crystal structure of a membrane-bound L -amino acid deaminase from Proteus vulgaris. *Journal of Structural Biology*, *195*(3), 306–315. https://doi.org/10.1016/j.jsb.2016.07.008

Keatinge-Clay, A. T., & Stroud, R. M. (2006). The Structure of a Ketoreductase Determines the Organization of the β-Carbon Processing Enzymes of Modular Polyketide Synthases. *Structure*, *14*(4), 737–748. https://doi.org/10.1016/j.str.2006.01.009

Korndörfer, I., Steipe, B. S., Huber, R., Tomschy, A., & Jaenicke, R. (1995). The Crystal Structure of Holo-glyceraldehyde-3-phosphate Dehydrogenase from the Hyperthermophilic BacteriumThermotoga maritima at 2.5 Å Resolution. *Journal of Molecular Biology*, *246*(4), 511–521. https://doi.org/10.1006/jmbi.1994.0103

Lončar, N., Fiorentini, F., Bailleul, G., Savino, S., Romero, E., Mattevi, A., & Fraaije, M. W. (2019). Characterization of a thermostable flavin-containing monooxygenase from Nitrincola lacisaponensis (NiFMO). *Applied Microbiology and Biotechnology*, *103*(4), 1755–1764. https://doi.org/10.1007/s00253-018-09579-w

Marchetti, G. M., Füsser, F., Singh, R. K., Brummel, M., Koch, O., Kümmel, D., & Hippler, M. (2022). Structural analysis revealed a novel conformation of the NTRC reductase domain from Chlamydomonas reinhardtii. *Journal of Structural Biology*, *214*(1), 107829. https://doi.org/10.1016/j.jsb.2021.107829

Minasov, G., Light, S. H., Halavaty, A., Shuvalova, L., Papazisi, L., Anderson, W. F., & Center for Structural Genomics of Infectious Diseases (CSGID). (2011). *1.45 Angstrom Crystal Structure of Shikimate 5-dehydrogenase from Listeria monocytogenes in Complex with Shikimate and NAD.: 3tnl* [Data set]. https://doi.org/https://doi.org/10.2210/pdb3TNL/pdb

Moritzer, A.-C., Minges, H., Prior, T., Frese, M., Sewald, N., & Niemann, H. H. (2019). Structure-based switch of regioselectivity in the flavin-dependent tryptophan 6-halogenase Thal. *Journal of Biological Chemistry*, *294*(7), 2529–2542. https://doi.org/10.1074/jbc.RA118.005393

Nakajima, Y., Nishiya, Y., & Ito, K. (2022). *Reduced enzyme of FAD-dependent Glucose Dehydrogenase at pH6.5: 7vkd* [Data set]. https://doi.org/10.2210/pdb7vkd/pdb

Osipiuk, J., Skarina, T., Onopriyenko, O., Savchenko, A., Edwards, A. M., Joachimiak, A., & Midwest Center for Structural Genomics (MCSG). (2008). *Putative NAD-dependent epimerase/dehydratase from Bacillus halodurans.* [Application/xml,application/pdf,chemical/x-mmcif,chemical/x-pdb]. Worldwide Protein Data Bank. https://doi.org/10.2210/PDB3E8X/PDB

Parsonage, D., Sheng, F., Hirata, K., Debnath, A., McKerrow, J. H., Reed, S. L., Abagyan, R., Poole, L. B., & Podust, L. M. (2016). X-ray structures of thioredoxin and thioredoxin reductase from Entamoeba histolytica and prevailing hypothesis of the mechanism of Auranofin action. *Journal of Structural Biology*, *194*(2), 180–190. https://doi.org/10.1016/j.jsb.2016.02.015

Sakuraba, H., Yoneda, K., Asai, I., Tsuge, H., Katunuma, N., & Ohshima, T. (2008). Structure of l-aspartate oxidase from the hyperthermophilic archaeon Sulfolobus tokodaii. *Biochimica et Biophysica Acta (BBA) - Proteins and Proteomics*, *1784*(3), 563–571. https://doi.org/10.1016/j.bbapap.2007.12.012

Satyanarayana, L., Burley, S. K., Swaminathan, S., & New York SGX Research Center for Structural Genomics (NYSGXRC). (2009). *Crystal structure of a Carbohydrate kinase (YjeF family) from Helicobacter pylori: 3k5w* [Data set]. https://doi.org/10.2210/pdb3k5w/pdb

Seattle Structural Genomics Center for Infectious Disease (SSGCID). (2018). *Crystal structure of rab gdp dissociation inhibitor alpha from Naegleria fowleri*. https://doi.org/https://doi.org/10.2210/pdb6C87/pdb

Seo, D., Muraki, N., & Kurisu, G. (2020). Kinetic and structural insight into a role of the re-face Tyr328 residue of the homodimer type ferredoxin-NADP+ oxidoreductase from Rhodopseudomonas palustris in the reaction with NADP+/NADPH. *Biochimica et Biophysica Acta (BBA) - Bioenergetics*, *1861*(3), 148140. https://doi.org/10.1016/j.bbabio.2019.148140

Settembre, E. C., Dorrestein, P. C., Park, J.-H., Augustine, A. M., Begley, T. P., & Ealick, S. E. (2003). Structural and mechanistic studies on ThiO, a glycine oxidase essential for thiamin biosynthesis in *Bacillus subtilis*. *Biochemistry*, *42*(10), 2971–2981. https://doi.org/10.1021/bi026916v

Shi, X., Miyakawa, T., Nakamura, A., Hou, F., Hibi, M., Ogawa, J., Kwon, Y., & Tanokura, M. (2017). Engineering a short-chain dehydrogenase/reductase for the stereoselective production of (2S,3R,4S)-4-hydroxyisoleucine with three asymmetric centers. *Scientific Reports*, *7*(1), 13703. https://doi.org/10.1038/s41598-017-13978-w

Siebold, C., Berrow, N., Walter, T. S., Harlos, K., Owens, R. J., Stuart, D. I., Terman, J. R., Kolodkin, A. L., Pasterkamp, R. J., & Jones, E. Y. (2005). High-resolution structure of the catalytic region of MICAL (molecule interacting with CasL), a multidomain flavoenzyme-signaling molecule. *Proceedings of the National Academy of Sciences*, *102*(46), 16836–16841. https://doi.org/10.1073/pnas.0504997102

Stanitzek, S., Augustin, M. A., Huber, R., Kupke, T., & Steinbacher, S. (2004). Structural Basis of CTP-Dependent Peptide Bond Formation in Coenzyme A Biosynthesis Catalyzed by Escherichia coli PPC Synthetase. *Structure*, *12*(11), 1977–1988. https://doi.org/10.1016/j.str.2004.08.007

Tararina, M. A., Janda, K. D., & Allen, K. N. (2016). Structural Analysis Provides Mechanistic Insight into Nicotine Oxidoreductase from *Pseudomonas putida*. *Biochemistry*, *55*(48), 6595–6598. https://doi.org/10.1021/acs.biochem.6b00963

Tereshko, V., Zaborske, J., Gilbreth, R., Dementieva, I., Collart, F., Joachimiak, A., Kossiakoff, A., & Midwest Center for Structural Genomics (MCSG). (2004). *2.4A X-ray structure of Urocanase protein complexed with NAD: 1x87* [Data set]. https://doi.org/10.2210/pdb1x87/pdb

Tsunematsu, Y., Maeda, N., Sato, M., Hara, K., Hashimoto, H., Watanabe, K., & Hertweck, C. (2021). Specialized Flavoprotein Promotes Sulfur Migration and Spiroaminal Formation in Aspirochlorine Biosynthesis. *Journal of the American Chemical Society*, *143*(1), 206–213. https://doi.org/10.1021/jacs.0c08879

Wallen, J. R., Mallett, T. C., Boles, W., Parsonage, D., Furdui, C. M., Karplus, P. A., & Claiborne, A. (2009). Crystal Structure and Catalytic Properties of *Bacillus anthracis* CoADR-RHD: Implications for Flavin-Linked Sulfur Trafficking. *Biochemistry*, *48*(40), 9650–9667. https://doi.org/10.1021/bi900887k

Wang, L., & Tonggu, L. (2020). *human BK channel reconstituted into liposomes: 6nd0* [Data set]. https://doi.org/10.2210/pdb6nd0/pdb

Wang, W., Li, J., Li, H., Fan, K., & Liu, Y. (2019). Crystal structure of AlpK: An essential monooxygenase involved in the biosynthesis of kinamycin. *Biochemical and Biophysical Research Communications*, *510*(4), 601–605. https://doi.org/10.1016/j.bbrc.2019.01.077

Zhang, Y., Wu, Y.-Q., Xu, N., Zhao, Q., Yu, H.-L., & Xu, J.-H. (2019). Engineering of Cyclohexanone Monooxygenase for the Enantioselective Synthesis of ( *S* )-Omeprazole. *ACS Sustainable Chemistry & Engineering*, *7*(7), 7218–7226. https://doi.org/10.1021/acssuschemeng.9b00224
